# Nutrient booms and busts suppress alternative stable states in microbial communities competing for essential nutrients

**DOI:** 10.64898/2026.12.29.777348

**Authors:** Sergei Maslov

## Abstract

Microbial communities often have alternative stable states, and a small environmental change can flip them abruptly and irreversibly from one to another. Competition for two essential nutrients, such as carbon and nitrogen, is a classical cause: in a chemostat, species that need them in different proportions can exclude one another, so that the first to arrive wins (founder control). Many natural habitats and most laboratory cultures are instead boom-and-bust environments, in which nutrients arrive intermittently (booms) and, once they are used up, species die or are diluted (busts). We ask how much multistability survives, depending on the strength of the booms (nutrient concentration relative to the half-saturation constant) and of the busts (logarithm of the dilution factor). For two species we derive the critical bust strength above which founder control is lost, because the faster species gains more during the boom than the more efficient one at its end. In random communities of generalists, which co-utilize all carbon and nitrogen sources, and of specialists, which use one of each, a tenfold dilution leaves less than a tenth of the media with several stable states, and stronger booms leave fewer. In the extreme limit of very rich media and strong dilution every medium has exactly one stable community. Random booms and busts act like regular ones with an effective bust strength. Alternative stable states caused by competition for nutrients should therefore be more common where these arrive steadily or in small portions, and rare where large pulses alternate with heavy losses.

## 1 Introduction

Microbial communities living in similar environments are often found in different compositions, and changes in nutrient supply can trigger abrupt and persistent transitions between them [1– 5]. Consumer–resource theory traces such alternative stable states to differences in how efficiently species convert nutrients into biomass [6–9]. In the classical example, due to Tilman, two species compete for two essential resources. When each is the better competitor for a different resource and consumes relatively more of it, whichever species arrives first excludes the other [8]. This outcome is known as founder control.

We previously extended Tilman’s scenario to chemostat communities that grow on several carbon and several nitrogen sources [9]. (Carbon and nitrogen are our example throughout; the analysis applies to any pair of essential nutrients, such as nitrogen and phosphorus.) Each species was a specialist, using one carbon and one nitrogen source. The number of states of such a community that resist invasion grows exponentially with the number of nutrients, and many of them can be stable in the same medium. This multistability requires that competitive abilities be misaligned: a strong competitor for its carbon source is a weak one for its nitrogen source, or vice versa. Strict specialization is an idealization, since many microbes co-utilize several sources of an element [10, 11]. In addition to specialists we therefore consider generalists, which co-utilize all sources.

A chemostat idealizes a steady supply of nutrients. Many microbial habitats are better described as boom-and-bust environments, in which nutrients arrive intermittently: each arrival starts a *nutrient boom*, a period of plenty and rapid growth. It ends when the nutrients are used up, and in the *bust* that follows species either die or are diluted. This “boom and bust” or “feast and famine” existence has long been recognized as the typical condition of bacteria [12]. Soil microbes are activated by rewetting and by fresh substrate [13, 14], marine bacteria bloom and crash on the organic matter released by phytoplankton [15, 16], and gut communities follow the daily feeding rhythm of their host [17, 18]. Busts, too, have many causes: the shock of drying and rewetting, which kills soil bacteria of most phyla [19, 20]; antibiotics, which can reduce gut bacteria by orders of magnitude within a day [21]; grazing by protists [22]; and viruses, which can end algal blooms [23, 24] and, as phages, make bacterial populations collapse [25, 26]. In the laboratory, booms and busts are imposed by serial dilution, in which a fraction of a culture is transferred into fresh medium after every growth cycle [27–29]. Resources are then exhausted one after another within each cycle, which creates temporal niches [30–34], and the outcome of competition depends on the order of depletion, on lag times and on metabolic strategies [32, 35–37]. These studies concerned substitutable resources. Whether the alternative stable states created by competition for two essential nutrients survive in boom-and-bust environments, and how strong the booms and busts must be to remove them, is to our knowledge unknown.

Here we answer this question using serial dilution as a well-controlled system, and then generalize to booms and busts that strike at random. Two parameters describe the environment. The *boom strength* is the richness of the medium: the concentration of a nutrient in units of its half-saturation constant. The *bust strength* is the logarithm of the dilution factor, by which each bust divides all populations. With ever weaker and more frequent busts the environment becomes a chemostat.

For two species, we derive the critical bust strength above which founder control is lost, and show that stronger booms lower it. Pairs of real phytoplankton species, with measured traits, follow the same trend. For random communities of generalists and of specialists with realistic parameters, we show that the share of media with two or more stable states falls as busts and booms get stronger. In the limit of strong booms and busts every medium has exactly one stable community.

## 2 Materials and Methods

### 2.1 Species and resources

The fresh medium contains *K* carbon sources and *M* nitrogen sources at concentrations *C*_1_, … , *C*_*K*_ and *N*_1_, … , *N*_*M*_ ; *c*_*i*_ and *n*_*j*_ denote their time-dependent concentrations in the culture. A *specialist* uses one carbon and one nitrogen source and is labeled by them, (*i, j*), with one specialist per pair, as in Ref. [9]. It has a maximal growth rate *g*_*ij*_, half-saturation constants 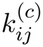 and 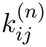, and yields 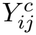 and 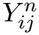 (biomass per unit of nutrient). Within a growth cycle the culture is a well-mixed batch, and the more limiting of its two nutrients sets the growth rate of a species at every moment, which is Liebig’s law of the minimum:

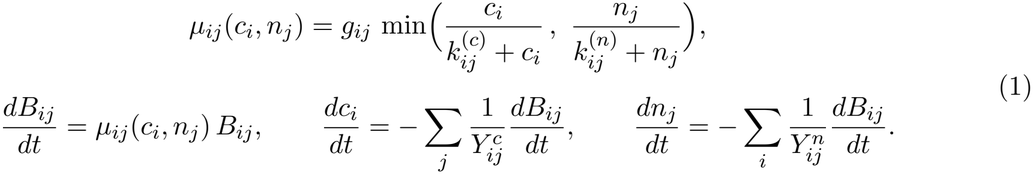

A *generalist a* co-utilizes all *K* carbon and all *M* nitrogen sources. Each source contributes to its growth in proportion to its concentration divided by the half-saturation constant of the species for it, as in the kinetics of growth on mixtures of substrates [10], and the element in shorter supply limits growth:

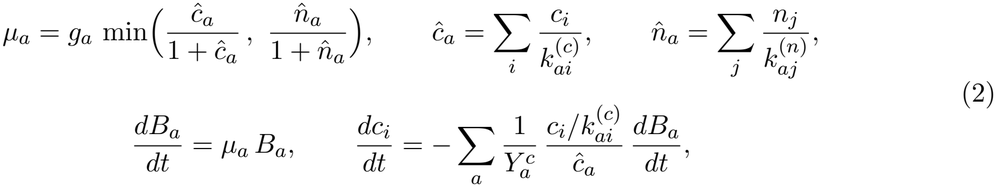

and likewise for the nitrogen sources. With a single source of each element, *K* = *M* = 1, a generalist and a specialist are the same.

The minimum is the classical description of growth on essential resources [8, 38]. Whether it or the product of the two Monod factors [39, 40] describes microbial growth better has not been settled experimentally [10, 41–44]. The two agree whenever one of the nutrients is in excess, which is the case during most of every growth cycle.

### 2.2 Serial transfer

At regular intervals *T* a fraction 1*/D* of the culture is transferred into fresh medium; *D >* 1 is the dilution factor. Every transfer is a bust of strength ln *D*, which divides all population densities by *D*, followed by a boom. If 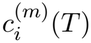 is what is left of carbon source *i* at the end of cycle *m*, the next cycle starts with

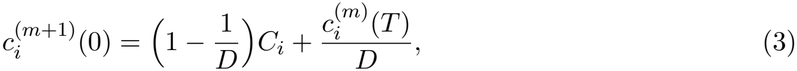

and likewise for nitrogen. The average dilution rate is *δ* = ln *D/T* , and the limit *D* → 1 at fixed *δ* is a chemostat, the model of Ref. [9]. We consider environments in which every boom runs to completion: the interval *T* between transfers is long enough for each species of the community to multiply *D*-fold. Since the model includes neither death nor a lag before growth resumes, the time between the end of growth and the next transfer does not matter (SI S3, Figure S3b).

### 2.3 Counting media with alternative stable states

A community is in a steady state when its composition repeats from one transfer to the next, which requires every species present to multiply exactly *D*-fold per cycle. It is *uninvadable* if no absent species of the pool can increase when rare. A medium has alternative stable states when two or more uninvadable, dynamically stable communities are possible in it. Which of them is found then depends on the ratio of the species at the start, and a gradual change of the medium causes abrupt transitions with hysteresis, known as regime shifts [5].

We measure multistability by the share of random media that have two or more stable states. For every sample we draw a new pool of species and a new medium and simulate the community from different inocula: one with all species equally abundant, one dominated by each species in turn, and a fixed number of random ones (SI S3). End states that differ by more than 2% in composition are followed further, with higher accuracy and a stricter test of stationarity, and the medium is counted if at least two of them remain distinct. Tested against the exact list of stable states of specialists in a chemostat, this count reported no false state and found 95% or more of the media with alternative stable states (SI S3, Figure S2); it is thus a slight underestimate. For specialists in a chemostat we use the exact list itself, and for two species an exact calculation without simulation (SI S3). Communities that do not settle, for example because they oscillate, are set aside; they are a small fraction of the total (SI S8).

### 2.4 Random pools with parameters representative of real microbes

The effect of dilution depends on how far the competitors differ in affinity compared with how far they differ in maximal growth rate (Section 3.1). The data behind our choice of these two spreads are reviewed in SI S2. Half-saturation constants for one resource vary over orders of magnitude and maximal growth rates far less [10, 45]. We draw both from log-normal distributions with standard deviations of the natural logarithm of 2.0 and 0.3. All draws are independent, as there is no evidence of a trade-off between the two [45]. The yields for carbon and for nitrogen are log-normal with median 0.44 and standard deviation 0.57, the values of Ref. [9]. The half-saturation constants of one species for similar sources of an element differ much less than those of different species [46, 47]. For generalists we therefore use

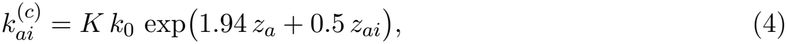

and likewise for nitrogen, where *z*_*a*_ (one per species and element) and *z*_*ai*_ (one per source) are independent standard normal numbers. The total spread is again 2.0, and the factor *K* makes *K* sources at a concentration *c* each worth about as much as a single source at *c*. We ignore hierarchical utilization (diauxie), in which sources are used one after another. Its advantages over co-utilization have been studied elsewhere [31, 34–37, 48] and are beyond the scope of this paper.

A pool has *K* carbon sources, *M* = *K* nitrogen sources and *K*^2^ species: either one specialist for every pair of sources or *K*^2^ generalists, with *K* = 2, 3 and 4. Two species that share one carbon and one nitrogen source are the case *K* = 1. Concentrations are measured in units of *k*_0_, the median half-saturation constant. The boom strength is *C/k*_0_, where *C* is the average concentration of a nutrient. A random medium divides the total 2*KC* among the 2*K* nutrients, with all divisions equally likely (a flat Dirichlet distribution). The dilution rate is one tenth of the median maximal growth rate. For a growth rate of one per hour, transfers are then 23 hours apart at *D* = 10 and 46 hours at *D* = 100, close to the 24 and 48 hours of common protocols; the exact interval does not matter. Figures show the bust strength on a logarithmic scale of *D* − 1, which is close to ln *D* for weak busts, labeled with *D*.

## 3 Results

### 3.1 Two species: founder control is lost above critical boom and bust strengths

We begin with two species that compete for one nutrient: a slow species *S*, the resident, which is alone in the culture, and a rare invader, the fast species *F* . The other nutrient of each species is in excess. *F* establishes itself if it multiplies more than *D*-fold during one cycle of the monoculture of *S*, that is, if its growth exponent 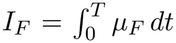 exceeds the bust strength ln *D* [49]. *F* grows faster than *S* when the nutrient is plentiful, Δ*g* = *g*_*F*_ − *g*_*S*_ *>* 0, but has the lower affinity for it, that is, the larger half-saturation constant, Δ*k* = *k*_*F*_ − *k*_*S*_ *>* 0. It wins if (SI S1)

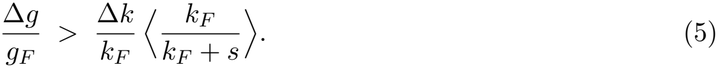

Here *s* is the concentration of the nutrient, and the angular brackets denote the average over one growth cycle in which time is counted in generations of *S*. The left side is the advantage of *F* in speed. The right side is its handicap in affinity, which counts only while the nutrient is scarce: the average is the share of the generations of *S* during which *F* is short of the nutrient. In a chemostat the nutrient is always scarce, the average is one, and Eq. (5) becomes Tilman’s rule that the larger ratio *g/k* wins. Nutrient booms lower the average and with it the worth of affinity. Along the cycle of *S* it equals

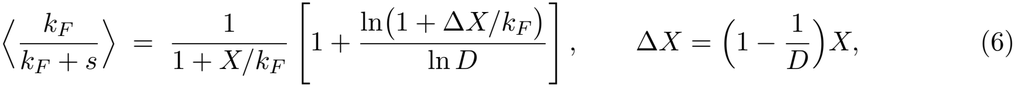

where *X* is the concentration of the nutrient in the fresh medium and Δ*X* the amount added at each transfer. The average falls as busts and booms get stronger. Equivalent conditions are known for a single resource supplied at intervals [49, 50]. Such a supply can favor fast growers over the species that wins at a steady supply [51], and it lets a few species coexist on one resource [32].

Figure 1a illustrates the condition. *F* needs ten times more nitrogen than *S* to reach half of its maximal growth rate, but this rate is 11% higher, so that *F* outgrows *S* above a concentration of 8 *k*, where *k* is the half-saturation constant of *F* for nitrogen. During a boom *F* gains while nitrogen is plentiful, and *S* gains at the end, when it runs out. The end of the boom is the same whatever its size, so *F* pays a fixed price in every cycle, whereas its gain grows with the boom. In a medium with 60 *k* of nitrogen *F* is short of it during 47%, 18% and 6% of the generations of *S* at *D* = 1.05, 1.3 and 4. By Eq. (5) it wins once this share falls below 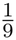. This happens at the critical bust strength ln *D*_crit_ = 0.57, that is, at *D*_crit_ = 1.77.

**Figure 1:**
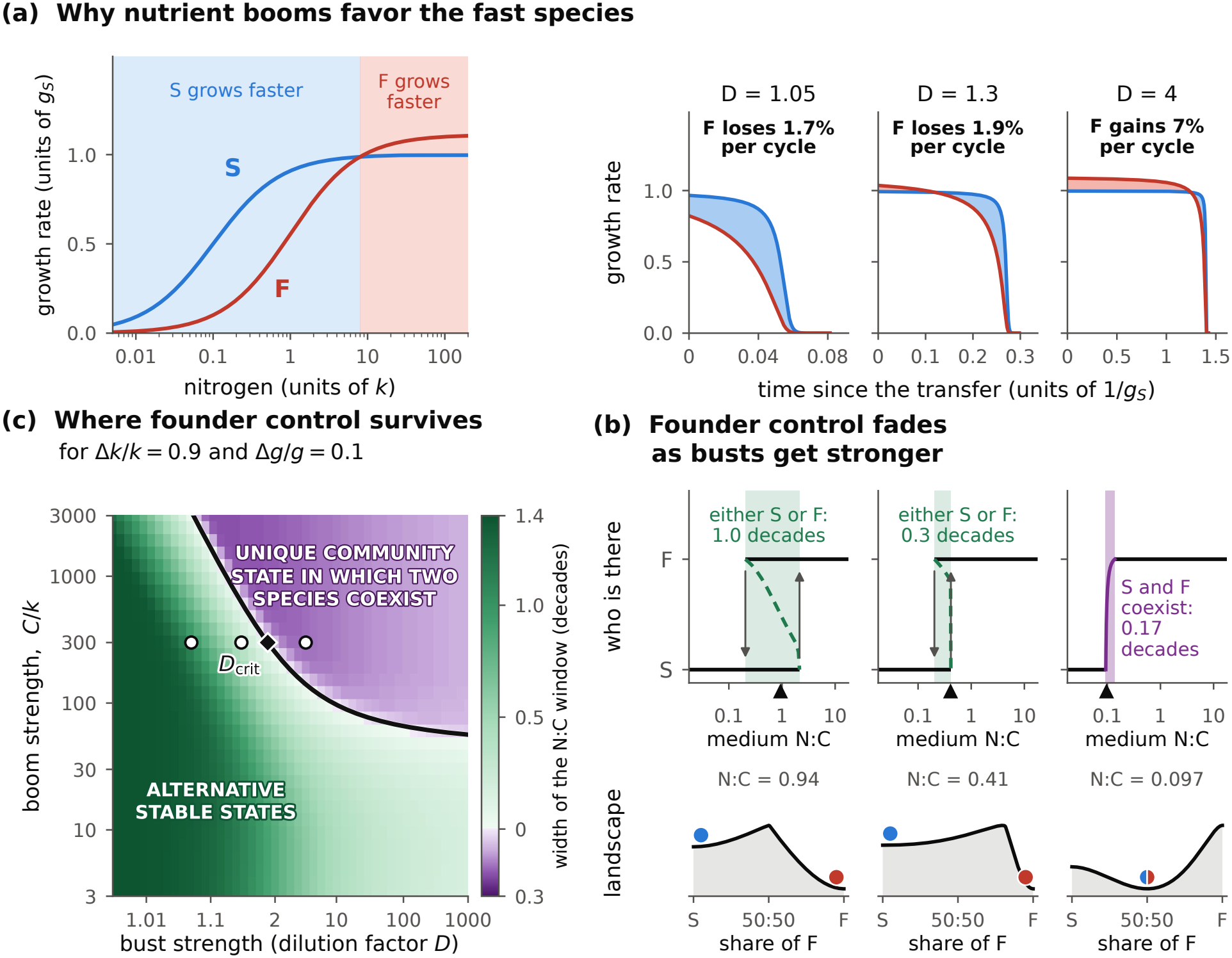
Founder control (green) gives way to coexistence (purple) as busts and booms get stronger. Two species compete for one carbon and one nitrogen source: *S* has the ten times higher affinity for nitrogen 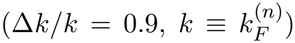 and *F* the higher maximal growth rate, by Δ*g/g* = 0.1. The medium of (a) and (b) contains *C* = 300 *k* of carbon. (a) Growth rates of *S* (blue) and *F* (red) against the nitrogen concentration (left) and during one nutrient boom in the monoculture of *S* at three dilution factors (right; each boom has its own time axis). *F* gains while nitrogen is plentiful (red areas) and loses at the end of the boom (blue areas); the two areas are equal at *D*_crit_ = 1.77. (b) Top: share of *F* against the N:C ratio of the medium. Black lines: stable states; dashed green line: unstable state; green band: alternative stable states; purple line and band: coexistence. Bottom: stability landscape at the medium marked by the triangle. (c) Width of the green and purple bands of (b), in decades of N:C, against the strength of the busts (logarithmic scale of *D* − 1) and of the booms, *C/k*. Line: the condition of Eq. (5) with equality, without fitted parameters. Circles: the three dilution factors of (a) and (b); diamond: *D*_crit_. The chemostat is the left edge.

Founder control needs two such contests. In Tilman’s configuration *F* has the higher affinity for carbon and *S* for nitrogen, and each consumes relatively more of the nutrient it is good at: *F* takes up *ρ*_*F*_ = 0.2 units of nitrogen per unit of carbon and *S* takes up *ρ*_*S*_ = 5 (all parameters are in SI S1). In a chemostat each species, once established, keeps the other out in all media with *ρ*_*F*_ *< N/C < ρ*_*S*_. The composition then follows a hysteresis loop as the N:C ratio is varied, and the stability landscape has two valleys (Figure 1b). Under serial transfer *S*, which is slower and also the weaker competitor for carbon, still cannot invade the carbon-limited culture of *F* . *F* , however, invades the nitrogen-limited culture of *S* once the busts are strong enough; this is the contest of Figure 1a. One edge of the window of alternative stable states therefore stays in place and the other moves toward it. In a medium with *C* = 300 *k* the window narrows from 1.4 decades of N:C in the chemostat to 1.0 at *D* = 1.05 and 0.3 at *D* = 1.3, and it closes at *D*_crit_ = 1.77. Beyond *D*_crit_ every medium has a single state. In a narrow band of media (at most 0.17 decades) this is the coexistence of a fast and an efficient species on one fluctuating nutrient, and elsewhere one species wins.

The stronger the booms, the weaker the busts that end founder control (Figure 1c): *D*_crit_ is about 8 at *C/k* = 100, 1.77 at *C/k* = 300, 1.17 at *C/k* = 1000 and 1.05 at *C/k* = 3000. In media with less than 40 *k* of carbon founder control survives at any dilution factor, but over a window that narrows as *D* grows. The carbon source of common laboratory media is supplied at roughly 10^2^ to 10^4^ times its half-saturation constant [10, 52]. At a hundredfold dilution the pair of Figure 1 keeps its founder control only if the maximal growth rates of the two species differ by less than 7% at *C/k* = 100 and 1% at *C/k* = 1000 (Figure S1).

### 3.2 Pairs of real phytoplankton species

To test our conclusion with measured traits we used a published compilation [53], which covers 15 phytoplankton species growing on phosphate and on nitrate (SI S7). For each of the 105 pairs we asked, with the exact two-species calculation, whether there is founder control at any N:P ratio of the medium.

In a chemostat this is the case for 11 pairs (10.5%). Under serial dilution the number falls, and it falls faster in richer media (Figure 2). With 1 *µ*M of phosphate 7% of the pairs have founder control at *D* = 1.1, 3% at *D* = 1.5 and none at *D* = 10. With 10 *µ*M it is gone at *D* = 1.2. Fixing nitrate instead of phosphate gives the same picture. At *D* ≤ 1.03 a few pairs gain founder control, so the total can slightly exceed that of the chemostat. Phytoplankton store nutrients during a boom, which the model leaves out, so the calculation does not predict the fate of a given pair.

**Figure 2:**
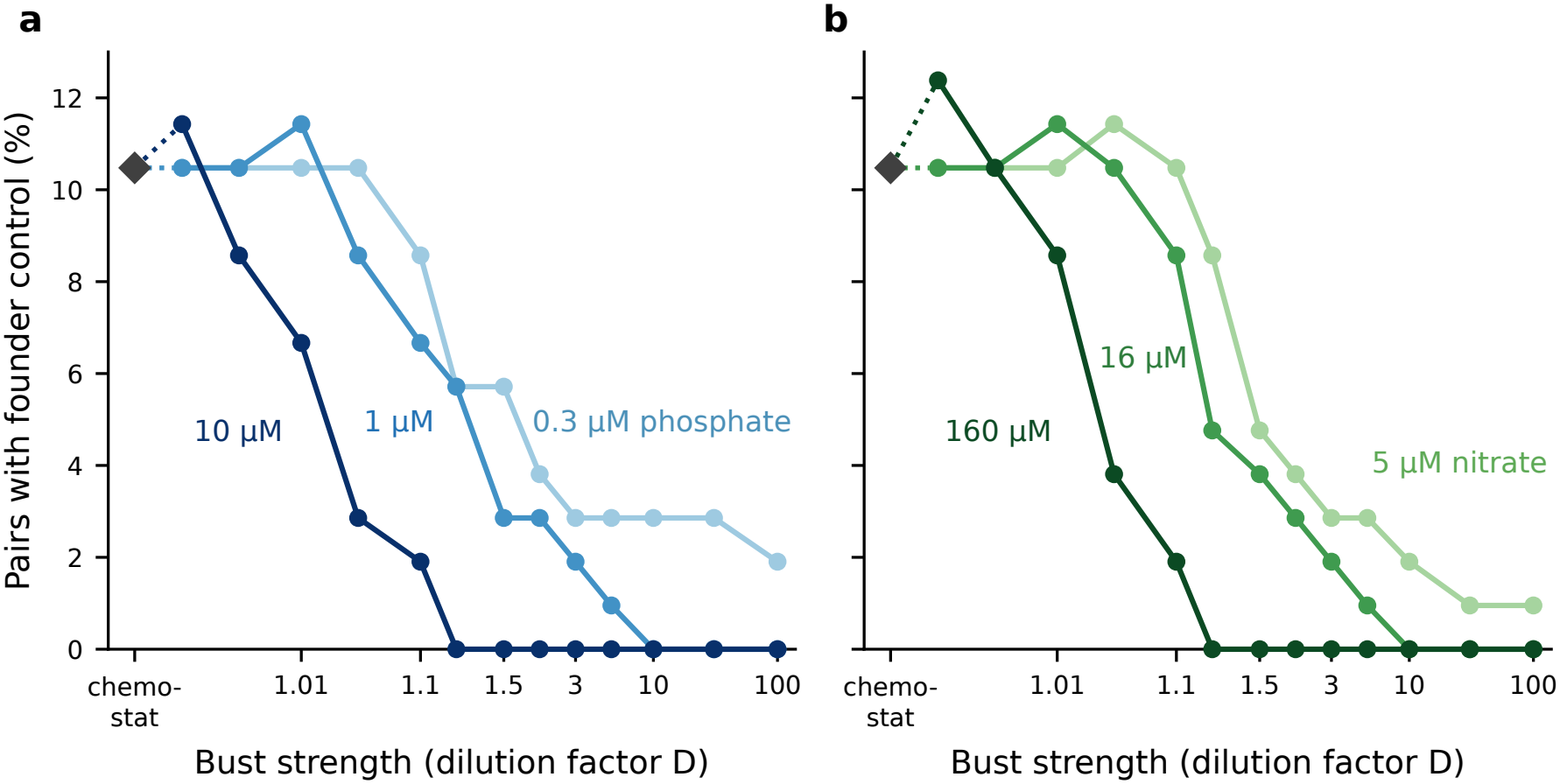
Pairs of real phytoplankton species lose founder control as busts get stronger, and sooner with stronger booms. Percentage of the 105 pairs of 15 species with measured traits [53] that have founder control at some N:P ratio of the medium, against the bust strength (logarithmic scale of *D*−1). Diamonds: chemostat. (a) The phosphate concentration of the medium is fixed and nitrate is varied. (b) Nitrate is fixed and phosphate is varied.

### 3.3 Complex communities: strong booms and busts remove most alternative stable states

For alternative stable states that involve many species [9] no condition like Eq. (5) is available, so we measured the share of random media with two or more stable states in simulations (Section 2.3).

In a chemostat generalists are far more multistable than specialists (Figure 3a). In the medium with *C* = 300 *k*_0_ two or more stable states are possible in 5% of random media for two species and in 13%, 26% and 35% for generalists with *K* = 2, 3 and 4, but only in 0.4%, 1.4% and 2.6% for specialists. Two specialists never share both of their nutrients, so alternative states of specialists need at least three species, which is why they are rare for *K* = 2.

**Figure 3:**
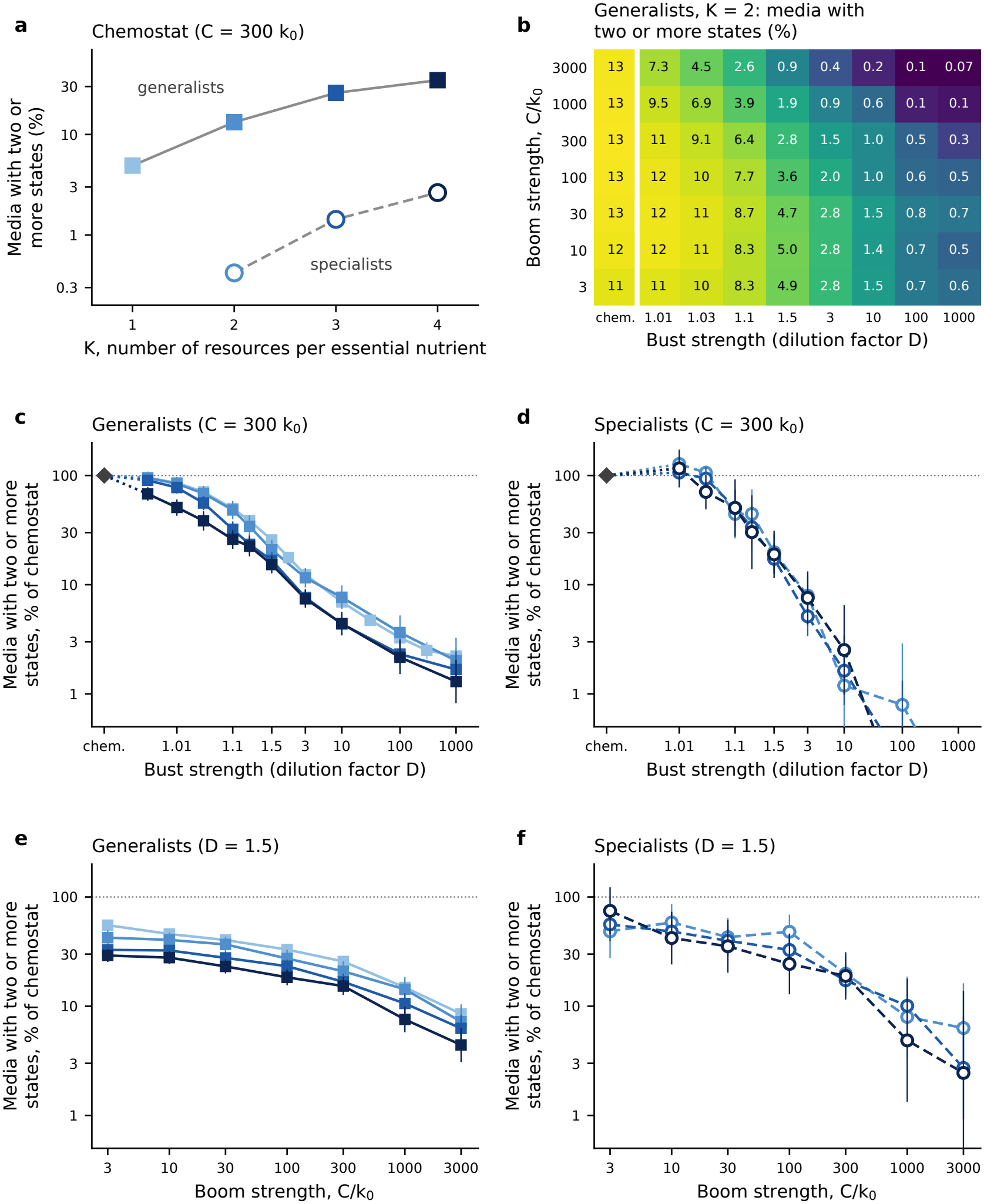
Alternative stable states are lost as busts and booms get stronger. Share of random media with two or more stable states; every sample is a new random pool in a new random medium. Squares: generalists; circles: specialists; color: *K*, the number of carbon and of nitrogen sources (*K* = 1: two species that share both sources, computed exactly). Bars: 95% intervals. (a) In a chemostat fed with a medium of average concentration *C* = 300 *k*_0_, *k*_0_ being the median half-saturation constant. (b) Against the strength of busts and booms, for generalists with *K* = 2. (c) and (d) Against the bust strength (logarithmic scale of *D* − 1), at *C* = 300 *k*_0_, in percent of the share in the chemostat. (e) and (f) Against the boom strength *C/k*_0_ at *D* = 1.5, in percent of the share in a chemostat fed with the same medium.

Serial dilution removes most of these states (Figure 3b to d). At *D* = 1.5, a dilution weaker than in most laboratory protocols, 15 to 26% of the chemostat share is left. A tenfold dilution leaves 4 to 8% for two species and for generalists and 1 to 3% for specialists, and a hundredfold dilution 2 to 4% and 1% or less. The decline is smooth and starts close to the chemostat: at *D* = 1.01 generalists with *K* = 2, 3 and 4 keep 84%, 78% and 51% of the chemostat share. Specialists with *K* = 2 are an exception very close to the chemostat: at *D* = 1.01 they have alternative states in 1.3 times as many media (SI S3), but at *D* = 1.1 about half of the share is lost.

Stronger booms, that is, richer media, leave fewer alternative states (Figure 3b, e and f). At *D* = 1.5 the share left falls from between 29 and 55% of the chemostat value at *C* = 3 *k*_0_ to between 4 and 9% at *C* = 3000 *k*_0_ for two species and for generalists, and from between 48 and 75% to between 3 and 6% for specialists, where the last values rest on one to four media each. Together they leave almost nothing: for generalists with *K* = 2 the share falls from 13% of random media in the chemostat to less than 0.1% at *D* = 1000 and *C* = 3000 *k*_0_.

Two mechanisms are at work. The first is that of Section 3.1: the larger the boom, the smaller the share of generations in which nutrients are scarce, so that maximal growth rates count for more than affinities, until one and the same trait decides the contest for carbon and the contest for nitrogen. This mechanism needs strong booms. If the contested nutrient alone set the growth rates, a dilute medium with *C* = 3 *k*_0_ would keep 89% of the alternative states of two species at *D* = 10, but only 17% remain (SI S3, Figure S3a). The second mechanism comes from the law of the minimum and needs strong busts. When *D* is large, most generations of a cycle take place in nearly fresh medium, and there the growth rate of a species may be set by the nutrient that is not the one exhausted at the end of the cycle. Fresh medium is the same whichever species is the resident. The species that grows faster in it therefore gains in both contests, whereas founder control requires each resident to leave behind a medium that the other cannot invade.

### 3.4 With very strong booms and busts every medium has a unique community

What replaces the alternative stable states can be found exactly in the *extreme boom-and-bust limit*, in which the fresh medium is far richer than the half-saturation constants and the dilution factor is large. Every species then grows at its maximal rate until a nutrient it needs is gone, and affinities no longer matter. Generalists share all of their sources, so all of them stop at the same moment, and the fastest grower excludes the rest whatever the medium. Specialists run out of different nutrients at different times, and their communities are found by a simple rule (SI S4, Figure S4). Rank the species by maximal growth rate. The fastest one is always present, and it exhausts whichever of its two nutrients it would run out of first. No slower species that needs this nutrient can multiply *D*-fold, and all of them are lost. The fastest of the remaining species is again present, and so on down the list. Every medium thus has exactly one community that resists invasion, and every start that contains all species of the pool leads to it. It has at most *K* + *M* – 1 species and is set by the ratios of nutrients in the medium. As these ratios change, species enter and leave gradually, from zero density, so there are no regime shifts. A single trait now ranks the consumers of every nutrient, whereas alternative stable states require a species to be strong in one contest and weak in another. There are 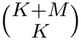 possible communities of specialists, that is, 6, 20 and 70 for *K* = *M* = 2, 3 and 4. Each has its own range of nutrient ratios, so that a medium can be designed for any one of them (SI S4).

Figure 4a shows how the full model approaches this limit in one pool of four specialists. Two stable states are possible on 48% of its map of media in the chemostat, on 36% at *D* = 1.5, 11% at *D* = 10, 4% at *D* = 100 and 0.7% at *D* = 1000. In a ten times richer medium at *D* = 1000 no media with two states are left, and the species present are those of the limit on 96% of the map. Some communities are typical of strong booms and busts: those shown in green and purple cover less than 2% of the map at *C* = 300 *k*_0_, whatever *D*, but 20% in the richer medium and 22% in the limit. Most pools lose their alternative states near *D* = 1; this one was selected to lose them slowly. In random pools at *D* = 100 the simulated community agrees with the prediction in 62 to 88% of the media at *C* = 300 *k*_0_, in 94 to 98% at *C* = 3000 *k*_0_ and in at least 98% at *C* = 10,000 *k*_0_, for generalists and specialists with *K* = 2 to 4 (Figure 4b).

**Figure 4:**
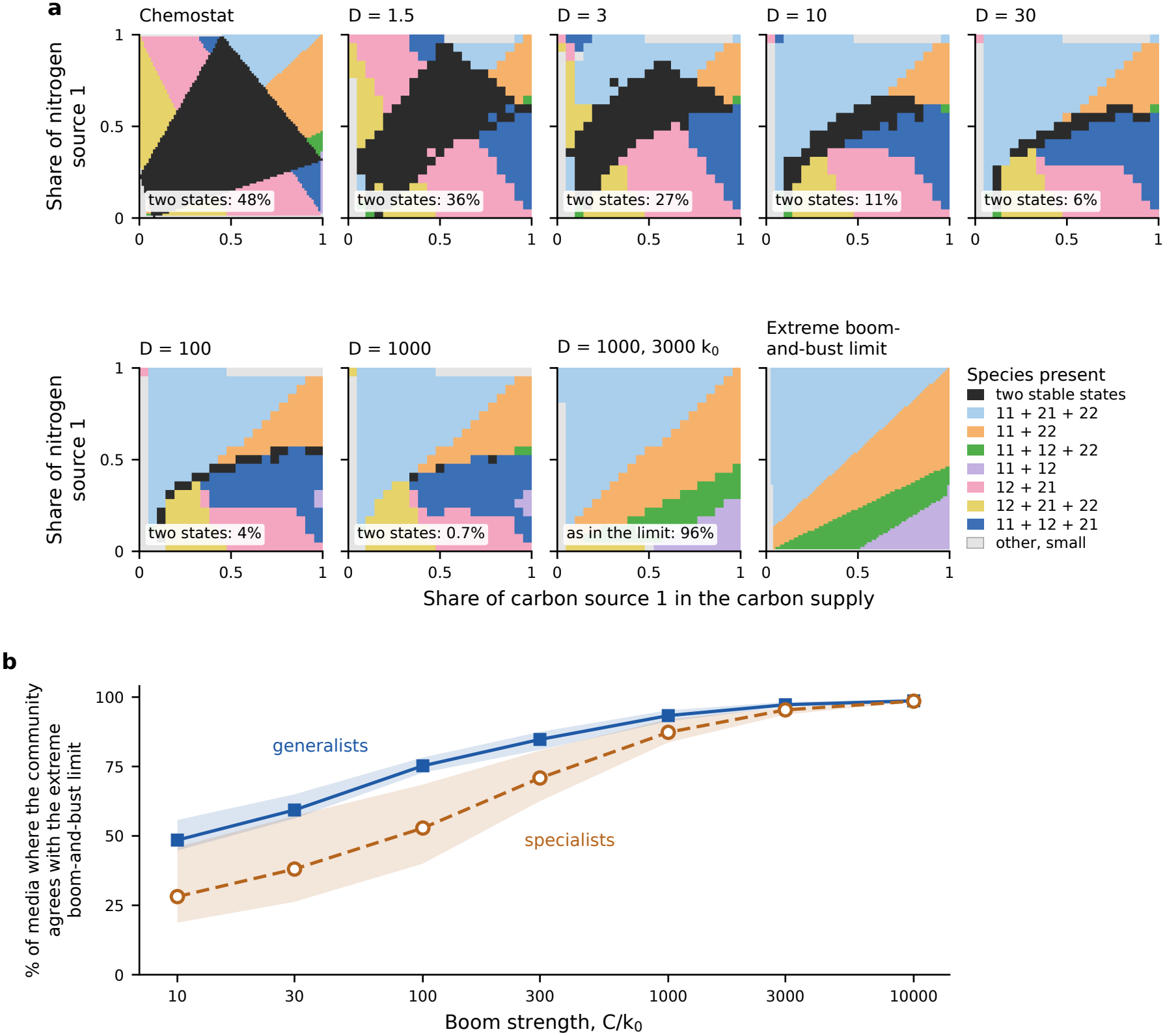
Alternative stable states give way to a single community set by the ratios of nutrients. (a) Communities of one pool of four specialists on two carbon and two nitrogen sources in media of fixed total carbon and nitrogen; axes: the shares of carbon source 1 and of nitrogen source 1. Dark: two stable states; colors: the species present where there is one. The last map is the extreme boom-and-bust limit itself; 11 + 12 stands for the specialists (1, 1) and (1, 2). The pool was selected among 400,000 random ones for a large and persistent region with two states and for a varied map in the limit; its maximal growth rates are nearly equal (SI S4). (b) Random pools at *D* = 100: share of media in which the simulated composition is within 5% of the prediction for the extreme boom-and-bust limit, against the boom strength. Lines: mean over *K* = 2, 3 and 4; bands: the range between them.

### 3.5 Irregular booms and busts act like regular ones

In nature booms and busts differ in strength and strike at irregular times. We therefore simulated environments in which they are separate random events (Figure 5a). A boom adds a random amount of nutrients, and a bust dilutes the culture by a random factor. Both strike at random times, so that several busts, or none, can fall between two booms. We assume that the time *T*_*j*_ between every boom *j* and the next event is long enough for the community to use up the nutrients. Nothing then changes until the next event, so only the order of the events matters. A medium has alternative stable states if communities that start from different inocula stay different although all of them go through the same events.

**Figure 5:**
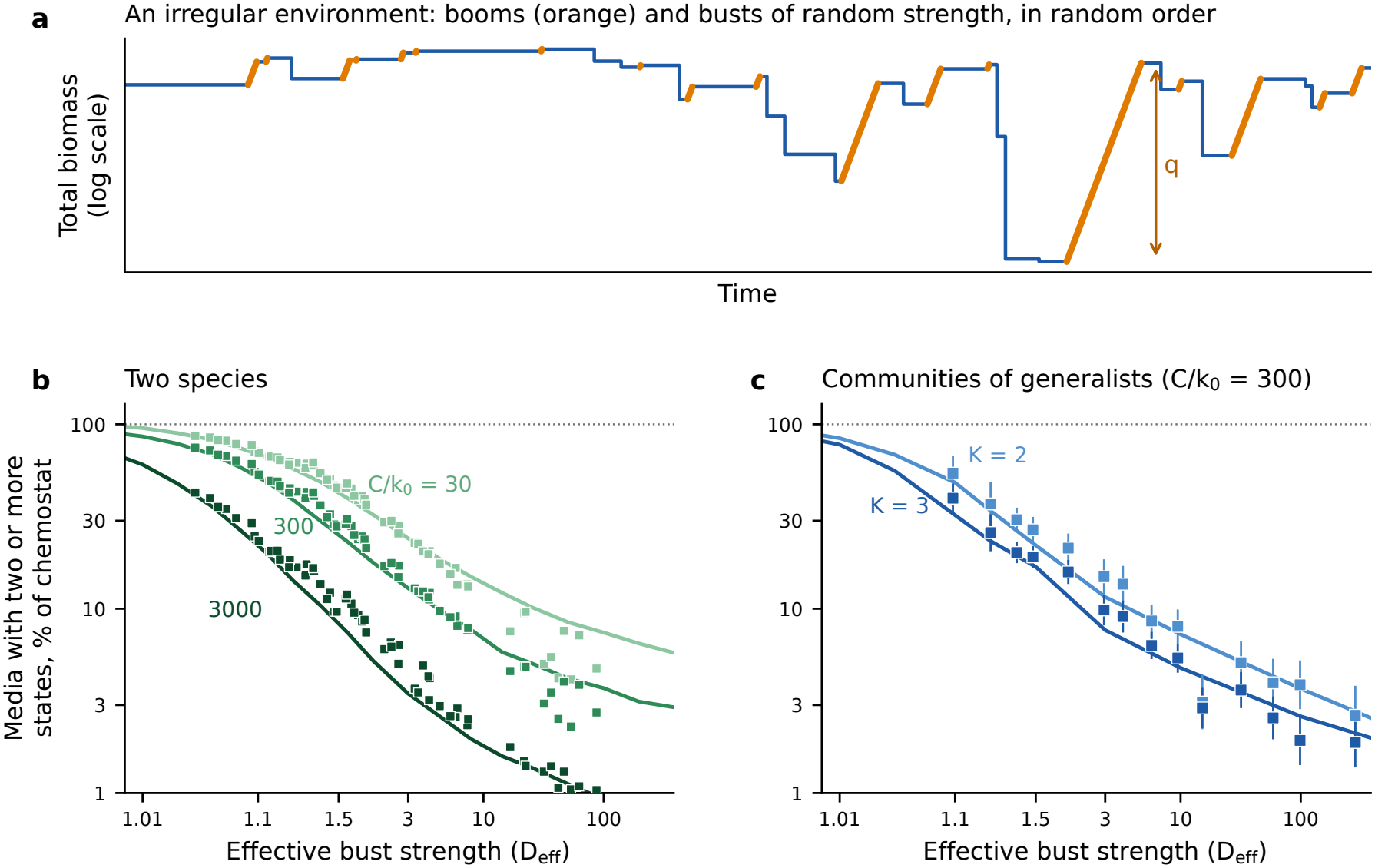
Irregular booms and busts remove alternative stable states like regular ones with the effective bust strength ln *D*_eff_. (a) Total biomass in an irregular environment. Booms (orange) and busts (vertical drops) have random sizes and strike in random order. *q*: growth of biomass in one boom, in factors of *e* ≈ 2.7. (b) and (c) Media with two or more stable states, in percent of the share in a chemostat. Lines: regular dilution. Symbols: irregular environments, each a different random sequence, at the effective bust strength of Eq. (7). (b) Two species, at three boom strengths. (c) Communities of generalists with *K* = 2 and 3 at *C* = 300 *k*_0_. Bars: 95% intervals.

Let *q* be the number of times that total biomass grows by a factor *e* ≈ 2.7 during a boom. This growth makes up for the busts since the previous boom, so that the average ⟨*q*⟩ is the average strength of all busts between two booms. In rich media a random sequence suppresses founder control about as much as regular busts of the strength ln *D*_eff_ given by

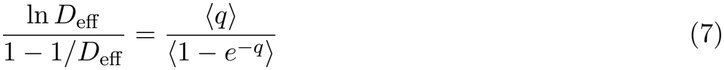

(SI S6). At this effective bust strength irregular environments fall close to the curves of regular dilution, for two species and for communities (Figure 5b and c). The effective strength is never smaller than the average ⟨*q*⟩ and usually larger, because most generations grow in the few booms that follow a series of busts: tenfold busts that are as frequent as booms act like regular 30-fold ones. Random ratios of the two nutrients reduce the number of alternative states further (SI S6).

## 4 Discussion

Competition for two essential nutrients creates alternative stable states in a chemostat. Little is left of them when the steady supply is replaced by nutrient booms separated by busts: a tenfold dilution per transfer leaves less than a tenth of the media with alternative stable states, for two species as for communities of generalists and of specialists, and stronger booms leave fewer. Pairs of phytoplankton species with measured traits behave in the same way. Founder control rests on each species being good at a different nutrient and shaping the medium to its own advantage. Strong booms make affinities irrelevant, so that the same species is favored in every contest, and strong busts replace the medium that the resident has shaped. What remains in the limit is one community per medium.

### Relation to experiments

Experiments generally support the direction of these effects. Stronger dilution favored the faster grower among soil bacteria [54], and in *E. coli* propagated by daily hundredfold dilution maximal growth rate and lag improved while the half-saturation constant did not [55]. Alternative stable states are nevertheless found in serial dilution experiments, and in one study they became more common in richer media [56], the opposite of what we predict. Where a cause was identified, it was a change of the environment by the organisms, such as a shift in pH [57, 58], mutual inhibition [29, 59] or cooperative growth [60]. One case remains unexplained. In a buffered medium a slow-growing soil bacterium excluded a fast-growing one at *D* = 10, the outcome was reversed at *D* = 10^4^, and at *D* = 100 the winner depended on the inoculum [61]. In our model the winner of a contest for a single nutrient can change with *D* only through coexistence (SI S1), so this pair must have interacted in more than one way.

These cases can be told apart by raising the concentrations of all nutrients at fixed ratios: alternative states caused by competition for nutrients should become rarer, those caused by pH or toxins more frequent. A buffer should remove the latter and leave the former. The starting point of our study is itself untested, as we know of no experiment that shows founder control by two essential nutrients in a chemostat. The closest attempt, with phytoplankton competing for phosphorus and light, found no trade-off between the two abilities and no alternative stable states [62]. A pair that does show founder control, transferred to serial dilution at increasing dilution factors, would provide the most direct test. Such a test may need a long time: in the example of Figure 1a the ratio of the two species changes by 2 to 7% per transfer, so that a hundredfold change takes 70 to 260 transfers. A short experiment will see an effect of the inoculum even where the theory predicts a single state.

### Limitations

First, starvation costs nothing in our model: growth resumes at once after every transfer. Real cells wait before they grow again, for a time that depends on how long they starved and on the element they ran out of [63–65]. Such lags are a second way of being good at one nutrient and bad at the other. If each species restarts first after the kind of starvation that it causes itself, each keeps the other out. In our simulations lags of one to three hours that differ between species make the loss of alternative stable states much softer: for generalists with *K* = 3 half of the chemostat share is left at *D* = 10 instead of 4% (SI S5, Figure S5). Most of these states are new ones, created by the lags. In the real species of Figure 2 lags restore founder control to its level in the chemostat, at *D* = 2 and *D* = 100 alike, if they differ between species by about one hour (standard deviation) for every day of starvation (SI S7, Figure S6). Differences of this size are plausible: the reported lags of phytoplankton range from none to three days [66–68], and up to eight in *Pseudo-nitzschia* [69]. What matters, however, is the difference between the two lags of a species: lags that are equally long after both kinds of starvation have almost no effect. The two lags were equal in two of three algae [66] but differed by more than a day in a diatom [67]. How far our conclusion holds in rich media thus depends on how this difference varies between species, which has hardly been measured.

Second, our generalists co-utilize all sources. Those that use only some of them lose their alternative states in the same way (SI S3, Table S1). Co-utilization, however, holds when the sources are scarce, and in rich media many microbes use them one after another [70, 71]. Third, the ratios of nutrients stay fixed, except in a test with two species (SI S6). A supply with fluctuating ratios can allow more species to coexist [34, 72, 73]. Our busts strike all species alike, unlike phages and antibiotics. We have also left out toxins, cross-feeding and the storage of nutrients inside cells, and we simulated at most four sources of each element. Finally, we considered two essential elements, and microbes need at least three: carbon, nitrogen and phosphorus. Two of our results do not depend on this number: Eq. (5) involves only the contested nutrient, and in the extreme limit every medium still has exactly one community of specialists (SI S4). We therefore expect strong booms and busts to suppress multistability for any number of essential nutrients.

### A prediction for irregular environments

These results can be tested outside the laboratory, where rain on dry soil or the collapse of a phytoplankton bloom releases nutrients at irregular times [13–16]. Two numbers place such an environment on the map of Figure 3b: the strength of its busts and that of its booms. The strength of the busts can be read from the booms, because over a long time the two balance: what a community loses in busts it regains by growth in booms. The growth of total biomass in individual booms therefore gives the effective bust strength ln *D*_eff_ , by Eq. (7), without knowledge of the species. The boom strength is the amount of nutrient in a boom relative to the half-saturation constants. If the nutrients of every boom are used up before the next event, we predict that alternative states caused by competition for nutrients become rarer as either strength grows: they should be most common where nutrients arrive steadily or in small, frequent portions, and rare where large pulses alternate with heavy losses. Of two environments with the same average strength of busts per boom, the more irregular one should have fewer of them. Lags that differ between species would weaken these trends. The test is whether communities with different histories stay different when they are exposed to the same sequence of events, for example in soil cores or mesocosms that receive the same rain.

## Acknowledgements

The author worked closely with several AI assistants (Claude, Anthropic; models Opus 5.5, Mythos 5.2 and Opus 5.6) to brainstorm ideas, search the literature, develop proofs, check arguments, write and run the simulation code, draw the figures, and write and edit the paper. The author verified all mathematical statements and proofs and takes full responsibility for the content.

## Study funding

This research was supported in part by grants from the NSF (DMS-2235451) and Simons Foundation (MPS-NITMB-00005320) to the NSF-Simons National Institute for Theory and Mathematics in Biology (NITMB).

## Conflicts of interest

The author declares no conflicts of interest.

## Data availability

The code (Python and C) and the data for all figures are available at https://github.com/ maslov-group/C-and-N-in-boom-and-bust-paper. The traits of the phytoplankton species were derived from the published compilation of Ref. [53].

## Supplementary Information

Reference numbers refer to the reference list of the main text.

## S1 Two species: the condition for invasion and the critical dilution factor

### The condition for invasion, Eq. (5)

We write the condition for any invader (inv) and any resident (res); in the main text they are *F* and *S*. Let the resident grow alone and exhaust, in every cycle, a nutrient whose concentration in the fresh medium is *X*; *s* is its time-dependent concentration. By Eq. (3) every cycle starts at *s* = Δ*X* = (1−1*/D*) *X*. The biomass of the resident follows the nutrient it has consumed, *B* = *Y* (*X* − *s*), and rises from *Y X/D* to *Y X*. The resident multiplies exactly *D*-fold per cycle, so its growth exponent is ln *D*, and the net gain of the invader per cycle is the area between the two growth-rate curves of Figure 1a, 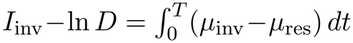. We assume that *s* limits both species throughout the cycle. Their growth rates are then in the ratio (*g*_inv_*/g*_res_) (*k*_res_ + *s*)*/*(*k*_inv_ + *s*), and with Δ*g* = *g*_inv_ − *g*_res_ and Δ*k* = *k*_inv_ − *k*_res_

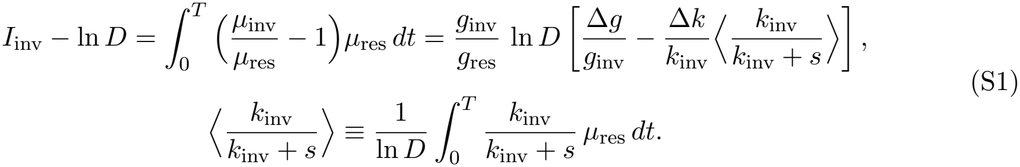

The weight *µ*_res_ *dt* = *d* ln *B* is the number of *e*-foldings by which the resident grows during *dt*. Every generation of the resident thus counts equally, and the time it spends waiting for the next transfer does not count. The invader wins if its net gain is positive, which is Eq. (5).

### The average, Eq. (6)

The nutrient can serve as the clock of the cycle, because *µ*_res_ *dt* = *d* ln *B* = *ds/*(*X* − *s*) with *s* running from Δ*X* down to zero:

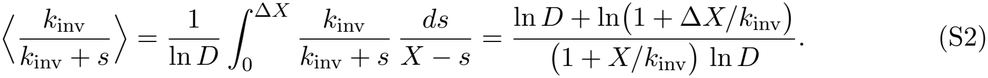

In a given medium it falls from 1 at *D* → 1 to 1*/*(1 + *X/k*_inv_) at *D* → ∞. For gentle dilution, *D* − 1 ≪ 1, it depends only on the amount added, ln(1 + Δ*X/k*_inv_)/(Δ*X/k*_inv_): the faster species gains in proportion to this amount and the species with the higher affinity only in proportion to its logarithm. Setting Eq. (S2) equal to 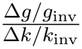 gives the critical dilution factor,

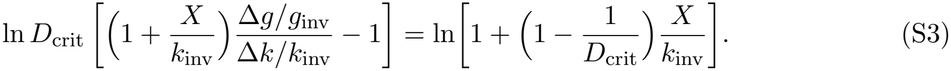

There are three cases. If Δ*g/g*_inv_ *<* Δ*k/*(*X* + *k*_inv_), the invader fails at every dilution factor. If Δ*g/g*_inv_ *>* Δ*k/k*_inv_, it succeeds at every dilution factor, even in a chemostat. In between, it succeeds above the unique root *D*_crit_ of Eq. (S3).

**Figure S1:**
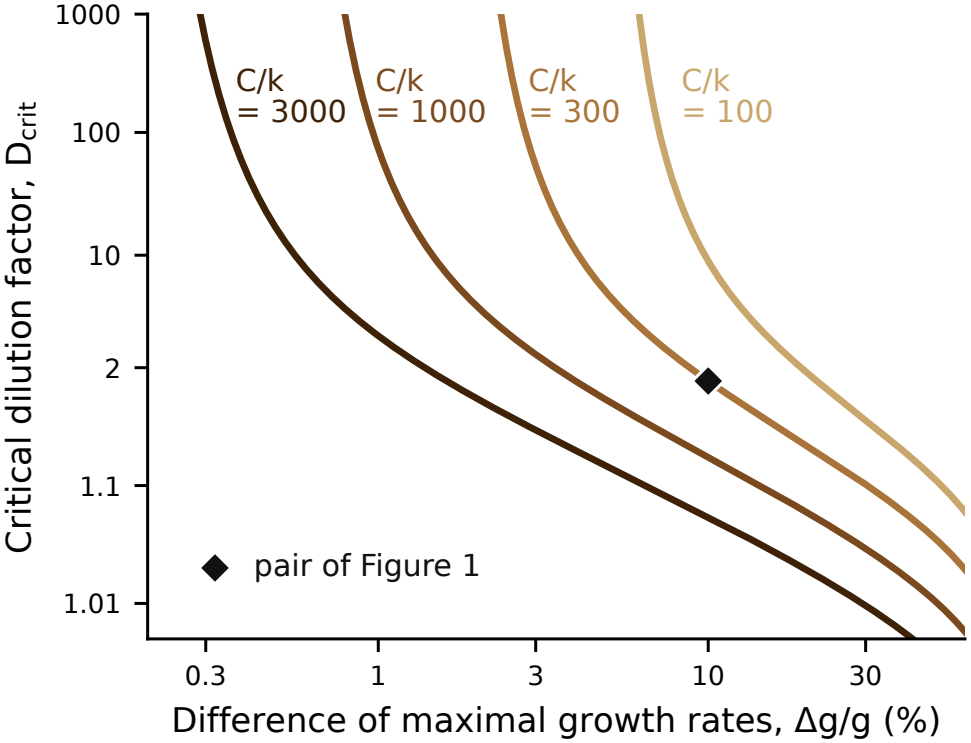
The more similar the maximal growth rates of two species, the stronger the dilution that ends their founder control. *D*_crit_ of Eq. (S3) with *X* = *ρ*_*F*_ *C* against Δ*g/g* = (*g*_*F*_ − *g*_*S*_)*/g*_*F*_ (logarithmic scale of *D* − 1), for media of four levels of richness. All other parameters are those of the pair of Figure 1, which is marked by the diamond. To the left of the point where a curve goes to infinity, at Δ*g/g* = Δ*k/*(*ρ*_*F*_ *C* + *k*), founder control survives at any dilution factor.

### Founder control needs two nutrients

Suppose that a single nutrient limits both species, and let *r*(*s*) = *µ*_*F*_ */µ*_*S*_ be the ratio of their growth rates. The average of Eq. (S2) does not contain the parameters of the resident, so it is the same whichever species is the resident. *F* invades *S* if ⟨*r*⟩ *>* 1, and *S* invades *F* if ⟨1*/r*⟩ *>* 1. Since ⟨1*/r*⟩ ≥ 1*/*⟨*r*⟩, at least one of the two always holds. Founder control is therefore impossible on one nutrient, whereas coexistence is possible, and when the winner changes with *D* it does so through coexistence.

### The pair of Figure 1

The parameters are *g*_*F*_ = 1, *g*_*S*_ = 0.9; half-saturation constants 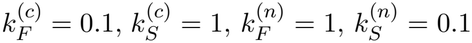 in units of 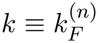; and yields 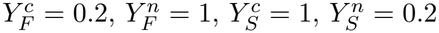, so that 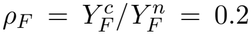 and *ρ*_*S*_ = 5. *S* cannot invade the carbon-limited monoculture of *F* , because it is both slower and the weaker competitor for carbon. One edge of the window of alternative stable states is therefore at *N* = *ρ*_*F*_ *C*, where *F* becomes carbon-limited. The other edge is where *F* first invades the nitrogen-limited monoculture of *S*. The window closes when this edge reaches *N* = *ρ*_*F*_ *C*, which is Eq. (S3) with *X* = *ρ*_*F*_ *C, k*_inv_ = *k*, 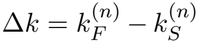 and Δ*g* = *g*_*F*_ − *g*_*S*_. The full model, in which carbon may limit *S* early in a strong boom, gives nearly the same values: *D*_crit_ = 1.1739 against 1.1740 from Eq. (S3) at *C/k* = 1000, 1.769 against 1.770 at *C/k* = 300, and 8.2 against 9.0 at *C/k* = 100. Figure S1 shows how *D*_crit_ depends on the difference in growth rates. Below *C* = 40 *k* the pair is in the first of the three cases, and the window narrows with *D* without closing.

### The transition is an exchange of stability

Below *D*_crit_ neither species can invade the other inside the window. Above *D*_crit_ each can invade the other in a window of comparable width, and the two coexist. The mixed state exists on both sides, as an unstable state below *D*_crit_ and a stable one above, and the rate at which the community approaches it vanishes at *D*_crit_.

### How Figure 1 was computed

(a) The growth rates on the right are those of *S* and of a rare *F* along the periodic monoculture of *S* at *N* = 60 *k*. The three booms last 0.08, 0.30 and 1.43 in units of 1*/g*_*S*_. The area between the curves equals the net gain of Eq. (S1). The red areas are 0, 0.0031 and 0.0916 at *D* = 1.05, 1.3 and 4, and the blue areas are 0.0175, 0.0225 and 0.0225. The label of each boom gives the change of the share of a rare *F* per cycle, 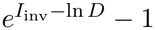. (b) The edges of the windows are the media at which the growth exponent of one species invading the monoculture of the other equals ln *D*, located by root-finding. The landscapes were obtained from simulated trajectories of both species, started on either side of the unstable mixed state (at *D* = 1.05 and 1.3) or from 1% and 99% of *F* (at *D* = 4): with *y* the share of *F* and *v*(*y*) the rate at which it changes per *e*-folding of growth of the community, the landscape is *U* (*y*) = − ∫ *v dy*. Each is drawn at the medium in which the mixed state is at *y* = 1*/*2 (at *D* = 1.3, where no such medium exists inside the window, at the closest one) and scaled to its own height. These heights are 0.022, 0.0018 and 0.00031 for the three columns, against 0.074 in the chemostat. The landscape thus flattens by more than two orders of magnitude, and above *D*_crit_ the approach to coexistence takes several thousand generations. (c) Signed width of the window on a grid of 47 dilution factors with *D* − 1 from 0.003 to 1000 and 31 values of *C/k* from 3 to 3000.

## S2 Random pools and the measurements behind them

### Pools

Maximal growth rates are *g* = *g*_0_*e*^0.3*z*^ with *g*_0_ = 10 *δ*; half-saturation constants have the median *k*_0_ = (*g*_0_ − *δ*)*/*47.5; yields are 0.436 *e*^0.57*z*^, one per species and element; every *z* is an independent standard normal number. Specialists have *k* = *k*_0_*e*^2.0*z*^, generalists the constants of Eq. (4). The medians follow Ref. [9]: (*g*_0_ − *δ*)*/k*_0_ = 47.5, in the units of that work, is the geometric mean of the competitive abilities used there, and the yields have the logarithmic mean and spread of the uniform distribution between 0.1 and 0.9 used there.

### Growth rates and half-saturation constants

For *Escherichia coli* growing on glucose at 37 ^°^C, the half-saturation constants compiled in Table 2 of Ref. [10] range from 33 micrograms to about 100 milligrams per liter across strains, physiological states and methods, a standard deviation of 2.1 in their natural logarithm. The maximal growth rates lie between 0.5 and 1.2 per hour, a standard deviation of 0.21. Part of the spread of the constants is the plasticity of one organism [10, 52]. A compilation of 247 measurements for many organisms and resources [45] likewise finds that half-saturation constants vary over orders of magnitude and maximal growth rates far less, with no evidence of a trade-off between the two. From these data we take 0.3 and 2.0. For carbon and nitrogen we know of no measurements of how the two constants of one species are related. For nitrogen and phosphorus in phytoplankton the correlation of the two competitive abilities is positive across cells of different sizes and negative among cells of the same size [74]. Without a reason to expect either sign we draw them independently.

### Generalists

When the sources are scarce, co-utilization is the rule [70, 75]. The growth law of Eq. (2) holds for *E. coli* in carbon-limited chemostats fed with mixtures of up to six sugars [10, 76]. For mixtures of nitrogen sources we found no comparable measurements and assumed the same law. For *E. coli* growing on galactose, maltose, ribose or fructose the half-saturation constants differ with a standard deviation of only 0.3 in their natural logarithm [46]. For seven species of bacteria and algae grown on nitrate or on ammonium [47] the two constants of one species differ as if drawn with a standard deviation of 0.6, whereas the standard deviation between species is 1.3 for nitrate and 0.7 for ammonium. The spread of 0.5 among the sources of one species in Eq. (4) follows these data. One maximal growth rate for all sources is supported by the same measurements: it varies between 0.57 and 0.87 per hour among the four sugars [46], and by less than 15% between nitrate and ammonium for six of the seven species [47].

### Yields

Only the ratio *ρ* = *Y* ^*c*^*/Y* ^*n*^, the nitrogen that a species needs per unit of carbon, affects the competition. The standard deviation of ln *ρ* is 0.57√2 = 0.8. The C:N ratio of biomass varies little, with a standard deviation of 0.2 in its natural logarithm among 12 strains of marine bacteria [77]. The fraction of consumed carbon that ends up in biomass varies more: with a standard deviation of about 0.3 in its logarithm in metabolic models of more than 200 species [78] and well above 1 in measurements on 20 lake bacteria [79]. The standard deviation of ln *ρ* in nature is thus between about 0.3 and more than 1. Figure S3c shows how the results depend on the three spreads.

## S3 Counting media with alternative stable states

### The count

A random medium is a point drawn uniformly from the simplex of the 2*K* nutrient concentrations with the sum 2*KC*. A sample is one random pool in one random medium. The community is started from *K*^2^ + 31 inocula: all species at equal densities; each species in turn at a density 1000 times that of the others; and 30 inocula with densities drawn log-uniformly over six decades. Each is followed until no density changes by more than 0.1% over successive windows of 20*/δ* and the last transfer leaves the composition unchanged. End states that differ by more than 2% (Bray–Curtis dissimilarity) are rerun with a higher accuracy of integration. Those that still differ are followed with a window ten times longer, and the medium is counted if at least two of them remain distinct. The final count is based on 6,000, 6,000 and 4,000 samples for generalists and 60,000, 30,000 and 6,000 for specialists with *K* = 2, 3 and 4 at each dilution factor *D* ≥ 3, and on fewer closer to the chemostat, where a sample takes more computing time (in Figure 3e and f 3,000, 3,000 and 2,000 for generalists and 15,000, 7,500 and 1,500 for specialists; in Figure 3b 3,000 at *D* = 1.5 and 1,500 at *D* ≤ 1.1). Because every sample has its own pool, the samples are independent, and the intervals are binomial.

### Generalists that use only some of the sources

The generalists of the paper use every source. To test this assumption we repeated the count for *K* = 3 at *C* = 300 *k*_0_ with incomplete diets: each species uses a random number of carbon sources, from one to three with equal probability, chosen at random, and in the same way one to three nitrogen sources. The factor *K* in Eq. (4) is replaced by the number of sources used, and everything else is unchanged. With incomplete diets fewer media have alternative states in the chemostat, but serial dilution removes them in the same way (Table S1). Specialists, the opposite extreme with a diet of one source of each element, lose their alternative states as well (Figure 3d).

### Specialists very close to the chemostat

At *D* = 1.01 specialists with *K* = 2 have two or more stable states in 214 of 40,000 random media, against 168 of the same media in the chemostat: 111 media gain alternative states and 65 lose them. This excess is small but not a fluctuation (*p <* 0.001, sign test; 73 against 50 and *p* = 0.05 in the 28,000 media that were added to test it), and we do not know its cause. At *D* = 1.03 it is gone (178 media), and for *K* = 3 and 4 the numbers at *D* = 1.01 do not differ significantly from those in the chemostat (76 against 74 of 5,000 media and 23 against 14 of 750).

**Table S1:**
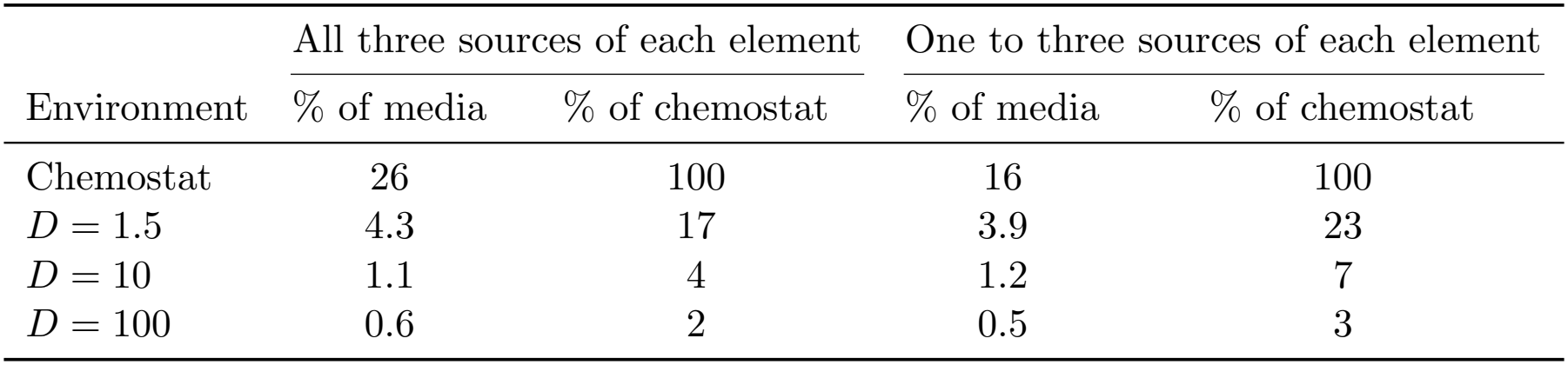
Generalists that use only some of the sources lose their alternative stable states like those that use all of them. *K* = 3, *C* = 300 *k*_0_. Percentage of random media with two or more stable states, and the same number relative to the chemostat. Incomplete diets: 287 of 1,740, 27 of 700, 20 of 1,720 and 9 of 1,720 media, from top to bottom.

**Figure S2:**
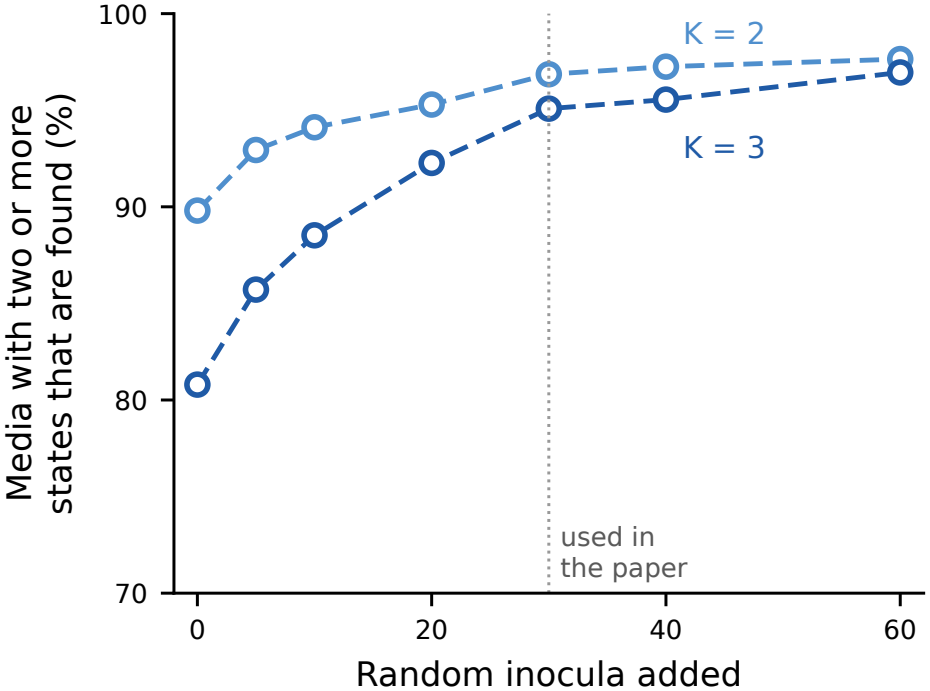
The simulation finds at least 95% of the media with alternative stable states. Specialists in a chemostat at *C* = 300 *k*_0_, for which all stable states can be listed exactly: share of the random media with two or more states on the list in which the simulation finds at least two, against the number of random inocula added to the *K*^2^ + 1 standard ones. 255 such media among 60,000 for *K* = 2 and 427 among 30,000 for *K* = 3. Dotted line: the number of random inocula used in the paper.

### Accuracy

For specialists in a chemostat all stable states can be listed exactly, as in Ref. [9]. Every nutrient limits at most one species; each such assignment of limiting nutrients is a linear system for the densities; and it is a stable state if all densities are positive, no absent species can grow, and all eigenvalues of the Jacobian are negative. We compared the count with this list for the specialists of this paper with *K* = 2 and *K* = 3 (Figure S2). Among 8,930 media with a single state on the list it never found two. It misses some media in which the rarer state is reached from few inocula: with the 30 random inocula of the paper it finds 97% of the media with two or more states for *K* = 2 and 95% for *K* = 3. For generalists, for which there is no exact list, 50 additional random inocula raised the number of such media in the chemostat from 97 to 102 of 400.

### Two species

Two species have alternative stable states when both monocultures persist and neither species can invade the other. This is decided by the growth exponents of Section S1, computed for the full law of the minimum, so the share of media can be obtained without simulating the competition. We used 100,000 random pairs, each in one random medium. The rare media in which a monoculture and a coexistence state are both stable are not included. In a direct comparison on the same 40,000 media at *C* = 300 *k*_0_ the simulation found all but at most two of the media with founder control at each dilution factor, and the additional media raised the share by a factor of 1.06, 1.13 and 1.17 at *D* = 10, 100 and 1000.

**Figure S3:**
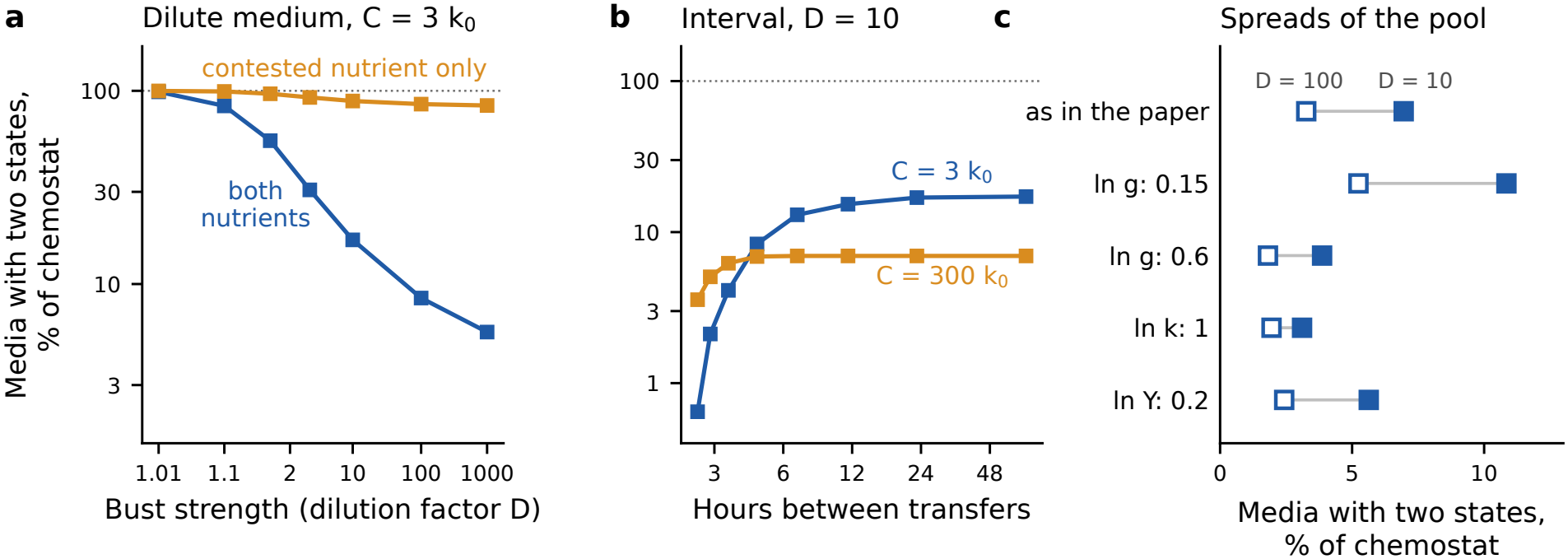
In dilute media alternative states are lost through the second nutrient (a), and the loss depends neither on the exact interval between transfers (b) nor on the exact spreads of the pool (c). Two species, 100,000 random pairs: share of media with alternative stable states, in percent of the chemostat share in the same media. (a) Medium with *C* = 3 *k*_0_: the scarcer of the two nutrients sets the growth rate at every moment, as in the model (blue), or only the nutrient that the resident exhausts does (orange). (b) *D* = 10 with different intervals between transfers, in hours for a median maximal growth rate of one per hour. (c) *C* = 300 *k*_0_ at *D* = 10 (filled) and *D* = 100 (open) for the spreads of the paper (*σ*_ln *g*_ = 0.3, *σ*_ln *k*_ = 2, *σ*_ln *Y*_ = 0.57; top row) and with one of them changed.

### Three checks

Figure S3 uses this calculation to test three assumptions. (a) In a dilute medium most alternative states would survive any dilution if only the contested nutrient set the growth rates. With the law of the minimum most of them are lost, because growth in nearly fresh medium is often limited by the nutrient that is not the one exhausted; for *D* ≥ 10 this is the case in about a third of the generations. (b) The interval between transfers does not matter once it exceeds about 5 hours in a medium with *C* = 300 *k*_0_ and 20 hours in one with *C* = 3 *k*_0_, for a median growth rate of one per hour at *D* = 10; the paper uses 23 hours. Shorter intervals leave fewer alternative states, because slow species are washed out. (c) The share that survives dilution depends on the spreads of the pool parameters, but its loss does not: at *D* = 10 between 3% and 11% of the chemostat share is left for all the spreads we tried. It is largest when the maximal growth rates of the species are most similar, as Eq. (5) predicts.

## S4 The extreme boom-and-bust limit

In this limit the fresh medium is far richer than the half-saturation constants and *D* is large, so that every species grows at its maximal rate until one of its nutrients is gone and then stops. We derive here the statements of Section 3.4 for specialists. Figure S4 illustrates them for one pool.

**Figure S4:**
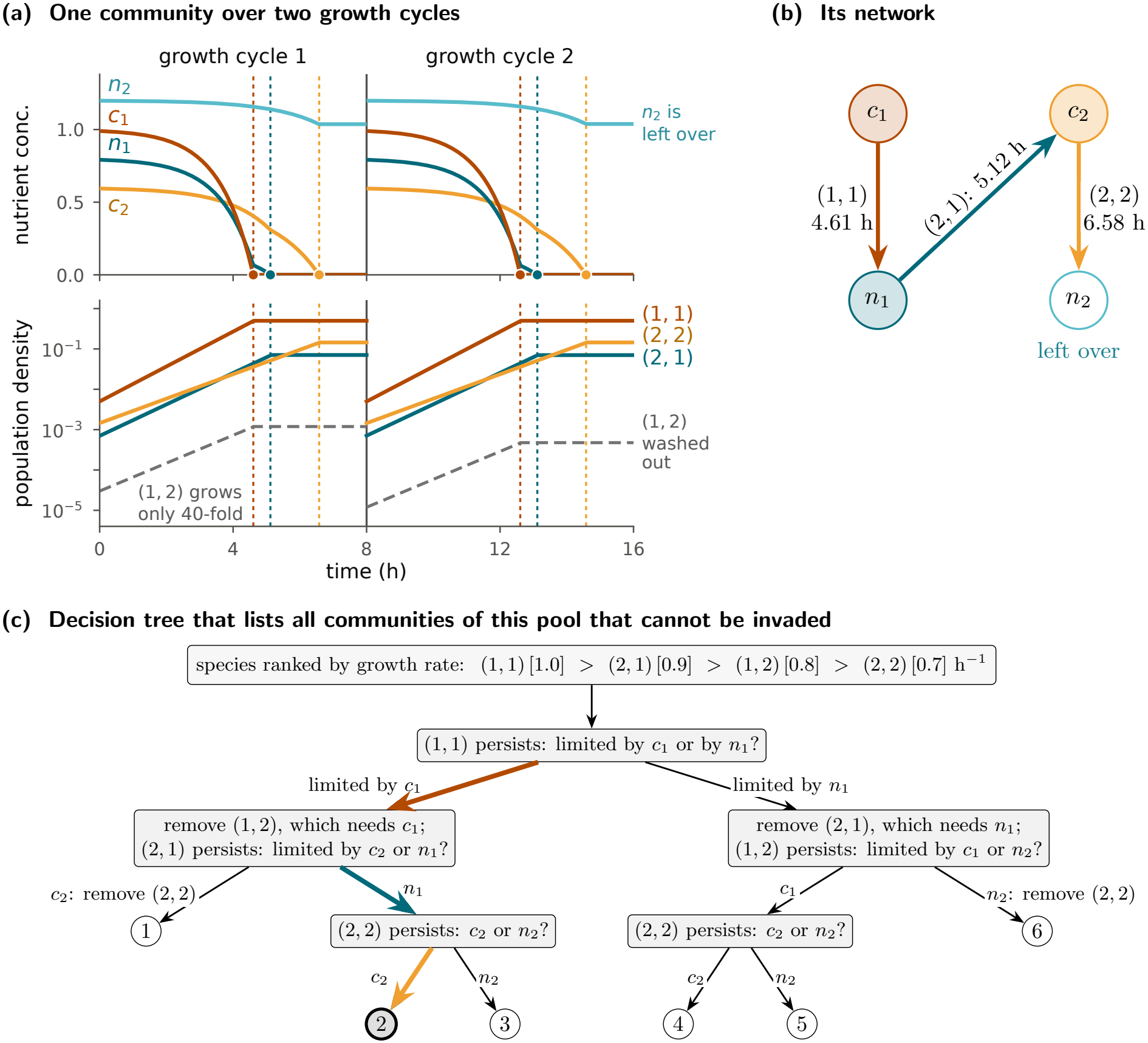
Specialists in the extreme boom-and-bust limit: the growth cycle of one community and the decision tree that lists all possible communities. Two carbon and two nitrogen sources, *D* = 100, maximal growth rates *g*_11_ = 1.0, *g*_21_ = 0.9, *g*_12_ = 0.8, *g*_22_ = 0.7 h^−1^ (yields and medium in the worked example below). (a) Top: nutrient concentrations (carbon sources in orange, nitrogen sources in teal). Every nutrient that is exhausted runs out when the species it limits has multiplied *D*-fold, at *τ*_*ij*_ = ln *D/g*_*ij*_; *n*_2_ is left over. Bottom: population densities. Each species has the color of the nutrient that limits it and stops growing when this nutrient runs out (vertical lines). Species (1, 2), introduced at low density (dashed), needs *c*_1_, which the faster species (1, 1) exhausts when (1, 2) has grown only 40-fold, less than *D*; it is washed out. (b) The network of this community. Each species is an arrow from the nutrient that limits it to its other nutrient, labeled with its depletion time. (c) At each step the fastest species still on the list is present and is limited either by its carbon or by its nitrogen source; every slower species that needs the exhausted nutrient is removed from the list. Each of the six leaves is one community that cannot be invaded (Table S2); the thick path leads to leaf 2, the community of (a) and (b). At each branch the medium decides which of its two nutrients the species would run out of first.

### Who persists

Let 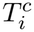 and 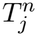 be the times at which the nutrients run out during a cycle, infinite for a nutrient that is left over. Species (*i, j*) grows until the first of its two nutrients is gone, and in a steady state it must have multiplied exactly *D*-fold by then:

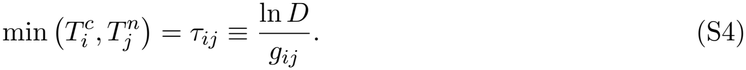

The nutrient that stops a species is its limiting nutrient. Two species stopped by the same nutrient would need equal growth rates, which we exclude as a coincidence, so every exhausted nutrient limits exactly one species, the slowest of its consumers that are present. An absent species can invade if 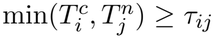. A community is therefore uninvadable when every absent species has at least one nutrient that a faster species exhausts.

### At most *K* + *M* − 1 species

Draw every species as an arrow from its limiting to its other nutrient (Figure S4b). Every nutrient has at most one outgoing arrow, and the depletion time increases along every arrow, so the arrows form trees, each of which ends in a nutrient that is left over. The number of species equals the number of exhausted nutrients and is at most *K* + *M* − 1. If a carbon and a nitrogen source were both left over, the species that uses this pair would invade; hence either all carbon sources or all nitrogen sources are exhausted.

### The decision tree lists all uninvadable communities

Rank the species by maximal growth rate and go down the list. The fastest species persists and is limited by one of its two nutrients. This nutrient is exhausted when the species stops, so every slower species that needs it is removed from the list. Repeat with the fastest species that remains until the list is empty (Figure S4c). *Every path down this tree is an uninvadable community* : each nutrient is claimed at most once, the unclaimed nutrient of a species is either left over or exhausted later by a slower species, and every removed species was removed because a faster one exhausts one of its nutrients. *Every uninvadable community is one of the paths*: when a species is reached, the nutrients already claimed are those exhausted by faster species. If one of them is its own, it cannot multiply *D*-fold and is absent. If neither is, it could invade and must therefore be present, and the nutrient that stops it determines the branch. The number of paths does not depend on the growth rates. In a community in which all nitrogen sources are exhausted, let *ℓ*_*i*_ be the number of nitrogen-limited species that feed on carbon source *i*. These *K* numbers add up to *M* , and they fix the community, because they force the choice at every branch: a species whose carbon source has already received its *ℓ*_*i*_ species must be limited by carbon, any other by nitrogen. There are 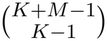 such communities. Exchanging carbon and nitrogen gives 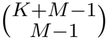 more, in total

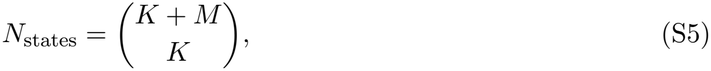

that is, 6, 20 and 70 for *K* = *M* = 2, 3 and 4. This is the lower bound derived for the chemostat in Ref. [9].

### One medium, one community

Over a cycle the biomass of a species grows from *B*_*ij*_*/D* to *B*_*ij*_. Equating what the species consume with what is supplied gives, after a common factor 1 − 1*/D* is canceled,

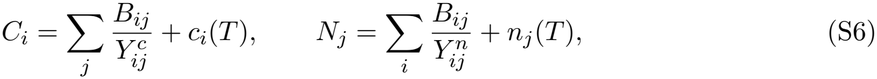

with *c*_*i*_(*T*) = 0 or *n*_*j*_(*T*) = 0 for exhausted nutrients. Solve these equations in the order in which the species stop growing. When species (*i, j*) is reached, all faster consumers of its nutrients have stopped and have left the amounts 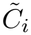 and *Ñ*_*j*_ for it. It exhausts its carbon source if 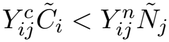 and its nitrogen source in the opposite case, and its density is 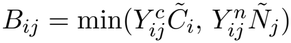. Exactly one branch is thus feasible at every step, so that every medium has exactly one uninvadable community, found by a single pass through the list. Only the ratios of concentrations matter. The media in which a given community is found, its supply range, form a cone, and the cones of all communities fill the space of media without overlap (Table S2). At the boundary between two cones one species fades out and another appears from zero density, so all transitions are gradual.

### Medium design

Read from right to left, Eq. (S6) designs a medium. Choose any path of the decision tree, any positive densities for its species and any positive leftovers for its unexhausted nutrients. The equation then returns the medium in which exactly this community is found.

### Stability

Number the species from fastest to slowest, and let *q*_*k*_ be the limiting nutrient of species *k* and *Y*_*k*_ its yield on it. The density of species *k* in the next cycle is its inoculum plus the yield of what the faster consumers of *q*_*k*_ leave for it:

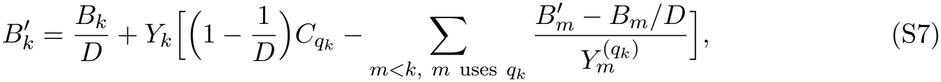

where 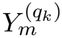 is the yield of species *m* on *q*_*k*_. The sum involves faster species only, so the Jacobian of this map is triangular with the eigenvalues 1*/D*, and the same holds for the leftovers. Perturbations of the densities of the species present therefore decay by the dilution factor in every cycle.

### Every start leads to this community

A single uninvadable community does not by itself exclude lasting oscillations. In this limit they are excluded: away from the boundaries between the cones, from any starting densities with all species of the pool present and for any *D >* 1, the community converges to the one found by the single pass, provided that the interval between transfers is long enough for every species to multiply *D*-fold. The total of a nutrient *q*, free and in cells, is conserved during growth, and at every transfer its distance from the supply *C*_*q*_ shrinks by the factor *D*. After a few transfers it equals *C*_*q*_ up to an error that vanishes geometrically. Take a cycle in which nutrient *q* runs out, at time *τ*_*q*_, and let species *k* be its fastest consumer. The consumers hold at most *C*_*q*_*/D* of the nutrient at the start of the cycle and all of it at time *τ*_*q*_, and none of them multiplies by more than 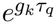. Hence

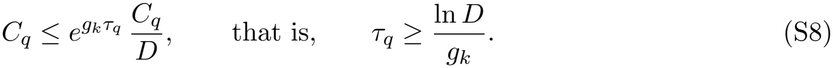

The fastest species of the pool, *k* = 1, is the fastest consumer of both of its nutrients. By Eq. (S8) it multiplies at least *D*-fold in every cycle, so its density cannot fall. The density is bounded by the supply and therefore converges, and the growth time of the species tends to ln *D/g*_1_. In Eq. (S8) equality then requires that in the end the fastest species holds all of the nutrient that stops it. A slower consumer *m* of this nutrient eventually changes by a factor of at most about 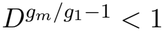 per cycle and dies out. What remains is the same problem for the species that do not need this nutrient, with the supply of the other nutrient of the fastest species reduced by what this species holds. The argument repeats for the fastest of the remaining species. The errors left by the earlier steps vanish geometrically, so their sum is finite and does not prevent convergence. After at most *K* + *M* −1 steps every species has either claimed one nutrient or died out, and the species that have claimed one are those of the single pass. We also followed 92 random starts in 46 random pools with up to four sources of each element and *D* between 1.05 and 100, from one depletion event to the next; all of them reached the predicted community.

**Table S2:** The six uninvadable communities of the pool of Figure S4 (the leaves of its decision tree), with the times at which nutrients run out and the share of random media in which each is found (media drawn uniformly from the simplex of the four concentrations). The six shares add up to one.

| State | Species (limiting nutrient) | Exhausted at *τ* (h) | Leftover | Share of media |
|---|---|---|---|---|
| 1 | (1, 1): *c*<sub>1</sub>, (2, 1): *c*<sub>2</sub> | *c*<sub>1</sub> 4.61, *c*<sub>2</sub> 5.12 | *n*<sub>1</sub>, *n*<sub>2</sub> | 0.246 |
| 2 | (1, 1): *c*<sub>1</sub>, (2, 1): *n*<sub>1</sub>, (2, 2): *c*<sub>2</sub> | *c*<sub>1</sub> 4.61, *n*<sub>1</sub> 5.12, *c*<sub>2</sub> 6.58 | *n*<sub>2</sub> | 0.277 |
| 3 | (1, 1): *c*<sub>1</sub>, (2, 1): *n*<sub>1</sub>, (2, 2): *n*<sub>2</sub> | *c*<sub>1</sub> 4.61, *n*<sub>1</sub> 5.12, *n*<sub>2</sub> 6.58 | *c*<sub>2</sub> | 0.092 |
| 4 | (1, 1): *n*<sub>1</sub>, (1, 2): *c*<sub>1</sub>, (2, 2): *c*<sub>2</sub> | *n*<sub>1</sub> 4.61, *c*<sub>1</sub> 5.76, *c*<sub>2</sub> 6.58 | *n*<sub>2</sub> | 0.160 |
| 5 | (1, 1): *n*<sub>1</sub>, (1, 2): *c*<sub>1</sub>, (2, 2): *n*<sub>2</sub> | *n*<sub>1</sub> 4.61, *c*<sub>1</sub> 5.76, *n*<sub>2</sub> 6.58 | *c*<sub>2</sub> | 0.053 |
| 6 | (1, 1): *n*<sub>1</sub>, (1, 2): *n*<sub>2</sub> | *n*<sub>1</sub> 4.61, *n*<sub>2</sub> 5.76 | *c*<sub>1</sub>, *c*<sub>2</sub> | 0.171 |

### Worked example

Figure S4 and Table S2 are for *K* = *M* = 2, *D* = 100, growth rates *g*_11_ = 1.0, *g*_21_ = 0.9, *g*_12_ = 0.8, *g*_22_ = 0.7 h^−1^ and yields 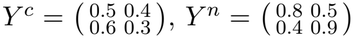 (rows: carbon source, columns: nitrogen source). Take the medium *C* = (1.0, 0.6), *N* = (0.8, 1.2). Species (1, 1) compares 0.5 × 1.0 = 0.5 with 0.8 × 0.8 = 0.64; it exhausts *c*_1_ and leaves 0.175 of *n*_1_. Species (2, 1) compares 0.6 × 0.6 = 0.36 with 0.4 × 0.175 = 0.07; it exhausts *n*_1_ and leaves 0.483 of *c*_2_. Species (1, 2) needs *c*_1_ and is lost. Species (2, 2) compares 0.145 with 1.08, exhausts *c*_2_ and leaves 1.04 of *n*_2_. The community is state 2. When *N*_1_ is raised, the density of (2, 2) falls to zero at *N*_1_ = 1.525, and beyond this point the community is state 1.

### Generalists

A generalist grows at its maximal rate as long as one carbon and one nitrogen source remain well above its half-saturation constants. All generalists use all sources, so in the limit all of them stop at the same moment, when the last source of one of the two elements is gone. In the monoculture of the fastest species this happens after it has multiplied *D*-fold, and every other species has multiplied less. In the monoculture of any other species the fastest one multiplies more than *D*-fold and invades. The only community that resists invasion is the fastest species alone, whatever the medium. Every start leads to it, by the argument above applied to the total of each element. In simulations at *C* = 10^5^ *k*_0_ all 200 random pools (*K* = 2 and 3, *D* = 100) ended in a single species, the fastest one in all but one of them.

### More than two types of nutrients

If every species needs one source of each of several types of nutrients, the argument for specialists does not change: going down the ranking of growth rates, each species that finds all of its nutrients exhausts the one that it would run out of first. The proof that every start leads to this community does not change either. In simulations of this limit at *D* = 100 with three types (two or three sources of each) and four types (two sources of each), all 360 random pools reached the community predicted by this rule from two different inocula.

### The pool of Figure 4a

Pools with *K* = 2 lose their alternative states quickly. Among 2,500 random pools of specialists 64 have two stable states on more than a tenth of the map in the chemostat, and half of these keep none of the tested media with two states at *D* = 1.1. To show the loss gradually we searched 400,000 random pools for nearly equal maximal growth rates (standard deviation of ln *g* at most 0.16), four or more communities that each cover at least 8% of the map in the limit, and two stable states on at least a fifth of the map in the chemostat. Of the 189 pools found we followed the 90 with the most similar growth rates to larger *D* and chose the one that keeps its alternative states longest. Its growth rates are 11.7, 11.1, 10.0 and 10.6 (in units of *δ*) for species 11, 12, 21 and 22. The chemostat map lists all stable states exactly on 80 × 80 media. The other maps have 21 × 21 media; each medium was started from its states at the previous, smaller dilution factor, from equal densities and from three random inocula.

## S5 Lags after starvation

### How lags enter the model

After a transfer a species neither grows nor consumes for a time

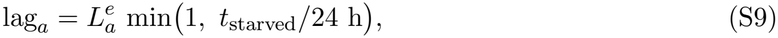

where *e* is the element, carbon or nitrogen, that limited the species at the end of the previous cycle, and *t*_starved_ is the time for which it grew at less than a tenth of its maximal rate. The full lag *L*_*a*_^*e*^ is one hour after carbon and three hours after nitrogen starvation, multiplied by *e*^0.5*z*^ with an independent *z* for every species and element (a typical factor of 1.6). Times are converted with a median growth rate of one per hour. The form follows measurements. Without starvation there is no lag: *E. coli* showed none when it was transferred at the onset of nitrogen starvation [80], and its growth did not pause when a chemostat was switched from nitrogen to carbon limitation [81]. Lags grow with the time starved, by about 0.3 to 0.4 hours per day over weeks in *E. coli* [63]; the saturation after 24 hours is a simplification. After 24 hours without nitrogen *E. coli* needs two to three hours to resume growth [64, 82], about 1.7 hours longer than after 24 hours without carbon [64], and a single mutation can lengthen one of the two lags by ten hours and the other by little more than one [64]. In a marine *Vibrio* starved for five days, respiration recovered at once after carbon starvation but only after more than three hours after nitrogen starvation [83]. For carbon and nitrogen we know of no measurement of both lags in several species, so the spread between species is an assumption. For nitrogen and phosphorus see SI S7.

### Why lags create alternative stable states

Consider two species in a rich medium. After starvation for element *e* species *a* needs the time 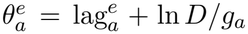 to multiply *D*-fold. The resident exhausts its limiting nutrient at the time *θ* of its own cycle, and an invader that has gone through the same starvation succeeds only if its *θ* is shorter. If species 1 exhausts element *e*_1_ and species 2 element *e*_2_, both monocultures resist invasion when

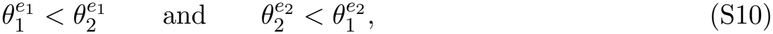

that is, when each species regrows first after the starvation that it causes itself. Without lags *θ* = ln *D/g* does not depend on the element, the faster species always wins, and Eq. (S10) cannot hold. The same is true of lags that differ between species but not between elements, as in the one-resource model of Ref. [49]. Without fitted parameters, Eq. (S10) predicts two stable states in 3.49% of random pairs and media at *D* = 10 and in 2.83% at *D* = 100; the simulations give 3.31% and 2.76%.

### Effect on random communities

Lags of this size make the loss of alternative states much softer (Figure S5a). For generalists with *K* = 3, two or more stable states are possible in 14%, 12%, 11% and 8% of random media at *D* = 1.5, 10, 100 and 1000, against 26% in the chemostat and 4.4%, 1.1%, 0.6% and 0.4% without lags. Most of these states are new: only 15 to 20% of the media with alternative states in the chemostat have them again under serial dilution with lags. What matters for generalists is that the lags differ between species (Figure S5b). Specialists that share a flask can run out of different elements, so for them lags that are the same in all species are enough to create alternative states. With lags many communities also never settle but change from transfer to transfer; these are not counted here.

**Figure S5:**
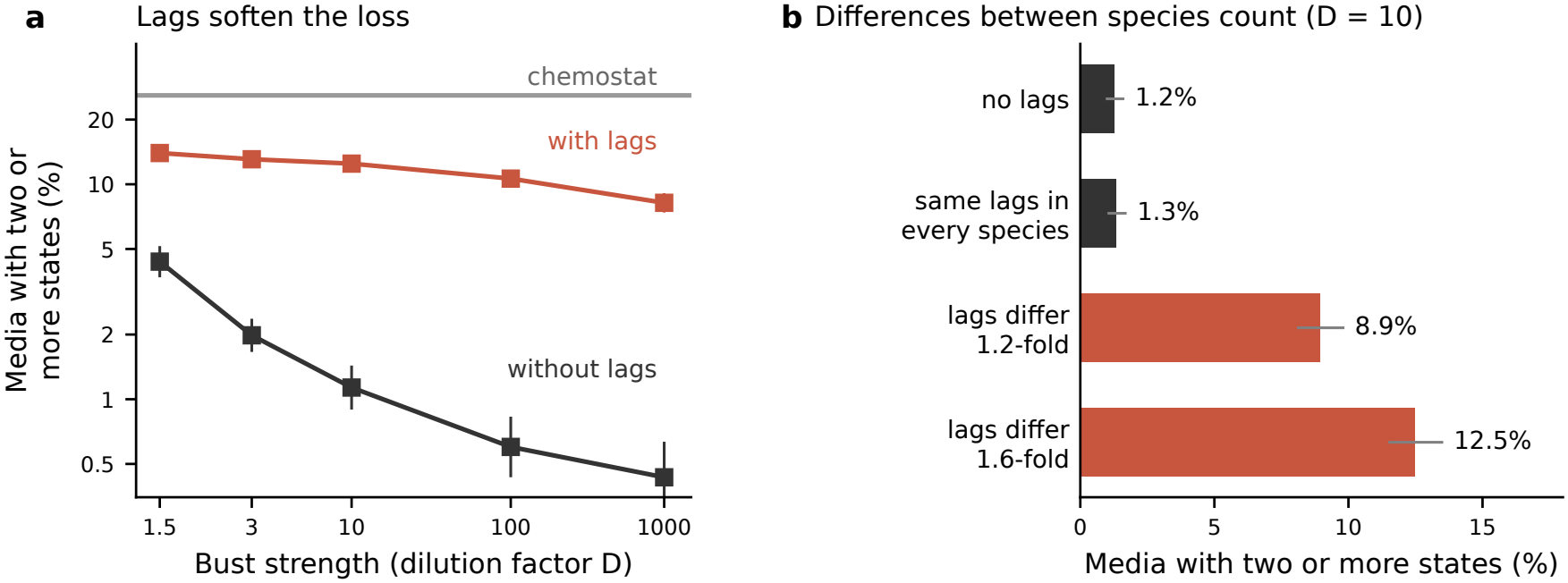
Lags after starvation create alternative stable states under serial dilution. Generalists with *K* = 3 at *C* = 300 *k*_0_; share of random media with two or more stable states. (a) Against the dilution factor, without lags and with the lags of Eq. (S9); the line at the top is the chemostat. (b) At *D* = 10, in the same 4,000 media: without lags; with the same lags in every species (1 h after carbon and 3 h after nitrogen starvation); and with lags that differ between species by a typical factor of 1.2 and 1.6. Bars: 95% intervals.

## S6 Irregular booms and busts

### Rules

Booms and busts are separate events. Both vary in strength, and they strike in random order. After every event the next one is a boom with probability 1*/*(1 + *b*) and a bust otherwise, independently of all earlier events. This is the order in which two kinds of events follow each other when each of them strikes at random times (two independent Poisson processes) and busts are *b* times as frequent as booms. The number of busts between two booms is thus itself random, with mean *b*, and is often zero.

- A *bust* divides all population densities and all concentrations of nutrients by a random factor. Its strength, the logarithm of this factor, is drawn from an exponential distribution with mean *ℓ*: weak busts are common and strong ones rare.
- A *boom* adds nutrients in the proportions of the medium, without dilution. The amount is drawn from a log-normal distribution.

### Assumption about the times between events

Let *T*_*j*_ be the time between boom *j* and the next event, whether this is a boom or a bust. We assume that every *T*_*j*_ is long enough for the community to grow until the limiting nutrients are used up. A species with the maximal growth rate *g* needs a time of about *q*_*j*_*/g* to grow by *q*_*j*_ *e*-foldings, so events must be rare compared with the duration of a boom. For regular dilution this is the condition of the main text that each species has the time to multiply *D*-fold. Since the model contains neither death nor lags, nothing changes after the nutrients are used up. The values of *T*_*j*_ then have no effect, and only the strengths and the order of the events matter. If the times are random, some of them will be too short even when events are rare; such booms, cut short by the next event, are not included in our calculations.

### Growth in a boom and the strength of the busts before it

Let *X*_*j*_ be the total amount of the limiting nutrient, in cells and medium, after boom *j*, Δ*X*_*j*_ the amount added by this boom, and *F*_*j*_ the product of the factors of all busts between booms *j* − 1 and *j* (*F*_*j*_ = 1 if there were none). The busts leave *X*_*j*−1_*/F*_*j*_, all of it in cells, and the boom raises it to

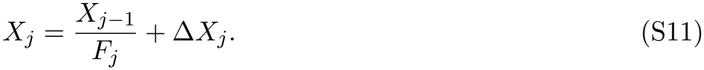

When the added nutrient has been used up, biomass has therefore grown by the factor 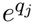 with

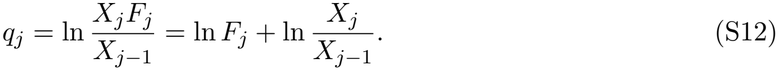

The growth in a boom makes up for the busts since the previous one. Over a long sequence the last term averages to zero, so that ⟨*q*⟩ = ⟨ln *F* ⟩ = *b ℓ* is the average strength of the busts between two booms. Regular serial dilution is the special case in which exactly one bust of strength ln *D* precedes every boom and all booms are equal; then *q*_*j*_ = ln *D* in every cycle.

### The effective bust strength

Boom *j* acts like one cycle of regular dilution with ln *D* = *q*_*j*_, and the gains of the invader in all booms add up. If every boom adds the same amount Δ*X*, the concentration that corresponds to *X* in Eq. (S2) is, by Eqs. (S11) and (S12), 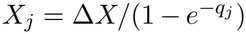. In a rich medium, Δ*X* ≫ *k*_inv_, the average over all generations is

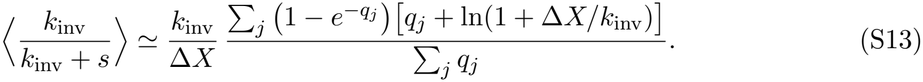

When the logarithm is the larger of the two terms in the square brackets, regular dilution has the same average if (1 − 1*/D*_eff_)*/* ln *D*_eff_ = ⟨1 − *e*^−*q*^⟩*/*⟨*q*⟩, which is Eq. (7). With *A* = ⟨*q*⟩*/*⟨1 − *e*^−*q*^⟩ its solution is

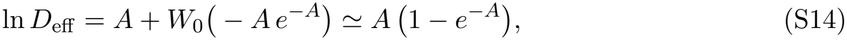

where *W*_0_ is the principal branch of the Lambert function. For tenfold busts that are as frequent as booms of equal size, ⟨*q*⟩ = 2.3, *A* = 3.6 and *D*_eff_ = 32.

### Irregular environments suppress more than regular ones

Since 1 − *e*^−*q*^ is a concave function of *q*, ⟨1 − *e*^−*q*^⟩ ≤ 1 − *e*^−⟨*q*⟩^. The right side of Eq. (7) is thus at least ⟨*q*⟩*/*(1 − *e*^−⟨*q*⟩^), which is the value of the left side at *D*_eff_ = *e*^⟨*q*⟩^. The left side increases with *D*_eff_ , and therefore *D*_eff_ ≥ *e*^⟨*q*⟩^, with equality only if the community grows by the same factor in every boom. Irregular busts thus act like regular ones that are stronger than their average.

### Two species

For Figure 5b we drew 60 environments with *b* between 0.3 and 3 busts per boom, a mean bust strength *ℓ* between 0.02 and 3.5, and a standard deviation of the logarithm of the boom sizes between 0.5 and 1.5; 400 booms are counted after a transient of 100. The richness of an irregular environment is *C* = Δ*C/*(1 − 1*/D*_eff_), where Δ*C* is the geometric mean of the boom sizes, weighted by the growth *q* in each boom. When *v e*-foldings of a boom remain, the free concentration of the limiting nutrient is *X*(1 − *e*^−*v*^), where *X* is its total amount in cells and medium after the boom. Every boom with the same *X* therefore follows the same curve, and the gains of the invader can be summed over all booms exactly. In 200,000 random pairs at *C* = 30, 300 and 3000 *k*_0_ the share of media with founder control is 0.7 to 1.5 times (90% of the cases; median 1.1) that of regular dilution at *D*_eff_ . Regular dilution at the average boom and the average growth per boom leaves 1.1 to 2.0 times as many such media as the irregular environment (median 1.2).

### Communities

For Figure 5c we drew sequences of 40 to 250 booms by the same rules (*b* from 0.3 to 3, *ℓ* from 0.03 to 3, standard deviation of the logarithm of the boom sizes 0.7 to 1.3). We selected 14 of them that cover *D*_eff_ from 1.1 to 295 and are clearly irregular, ln *D*_eff_ *>* 1.35 ⟨*q*⟩; ⟨*q*⟩ ranges from 0.03 to 4.1. Each sequence is repeated until the community settles. Pools, media, inocula and the count of stable states are those of Figure 3 (SI S3), except that a community has settled when its densities no longer change from one repeat of the sequence to the next. We simulated 1,000 media per environment for *D*_eff_ *<* 1.25, 4,000 for *D*_eff_ up to 4 and 8,000 above. For regular dilution the same program found the same media as the count of SI S3 in a test with 600 media. The curves for regular dilution are those of Figure 3c, here with 4,000 media at *D* = 1.5 and 8,000 at *D* = 10 and 100. Together the irregular environments have 1,062 (*K* = 2) and 1,447 (*K* = 3) media with two or more stable states, against 981 and 1,338 expected from regular dilution at *D*_eff_ and 1,519 and 2,068 from regular dilution at the average growth per boom. In single environments the number is 0.5 to 1.4 times that expected at *D*_eff_ . The average excess of 8% is small but systematic: in five environments with *D*_eff_ close to a dilution factor that was simulated in the same media, 974 media have alternative states, against 884 under regular dilution.

The largest deviation in Figure 5c, at *D*_eff_ = 15, is an environment in which a third of all growth takes place in a single boom. Such long stretches of growth in nearly fresh medium act through the second mechanism of Section 3.3, which Eq. (7) leaves out, and suppress alternative states even more.

### Random ratios of nutrients

If the C:N ratio also varies from boom to boom, founder control becomes rarer still. When the logarithm of the ratio has a standard deviation of 0.3, 1 and 2, the share of media with founder control falls by 4 to 14%, 23 to 88% and 54 to 100% in four environments with *D*_eff_ between 1.07 and 76 (20,000 pairs, *C* = 300 *k*_0_), while coexistence becomes more frequent. In none of them did it rise.

## S7 Pairs of real phytoplankton species

### Traits

The compilation of Ref. [53] contains, for 15 species and for both phosphate and nitrate, the half-saturation constant of uptake *k*_up_, the maximal uptake rate *V* , the minimal quota *Q*_min_ (the content of the nutrient at which a cell stops growing) and the maximal growth rate *µ*_∞_. Growth that depends on the quota *Q* as *µ* = *µ*_∞_(1 − *Q*_min_*/Q*), with uptake *µ Q* = *V s/*(*k*_up_ + *s*) from the concentration *s*, is at steady state equivalent to the growth law of our model with

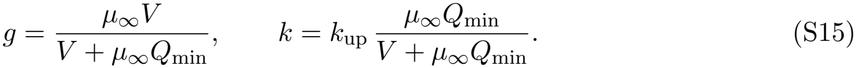

Several measurements of one species were averaged geometrically, as were its two values of *g*. The nitrogen needed per unit of phosphorus is the ratio of the minimal quotas (Table S3). The standard deviations of the natural logarithms are 0.53 for *g* (0.3 in our pools), 1.4 and 1.9 for the half-saturation constants for phosphate and nitrate (2.0), and 0.84 for the N:P requirement (0.8).

**Table S3:**
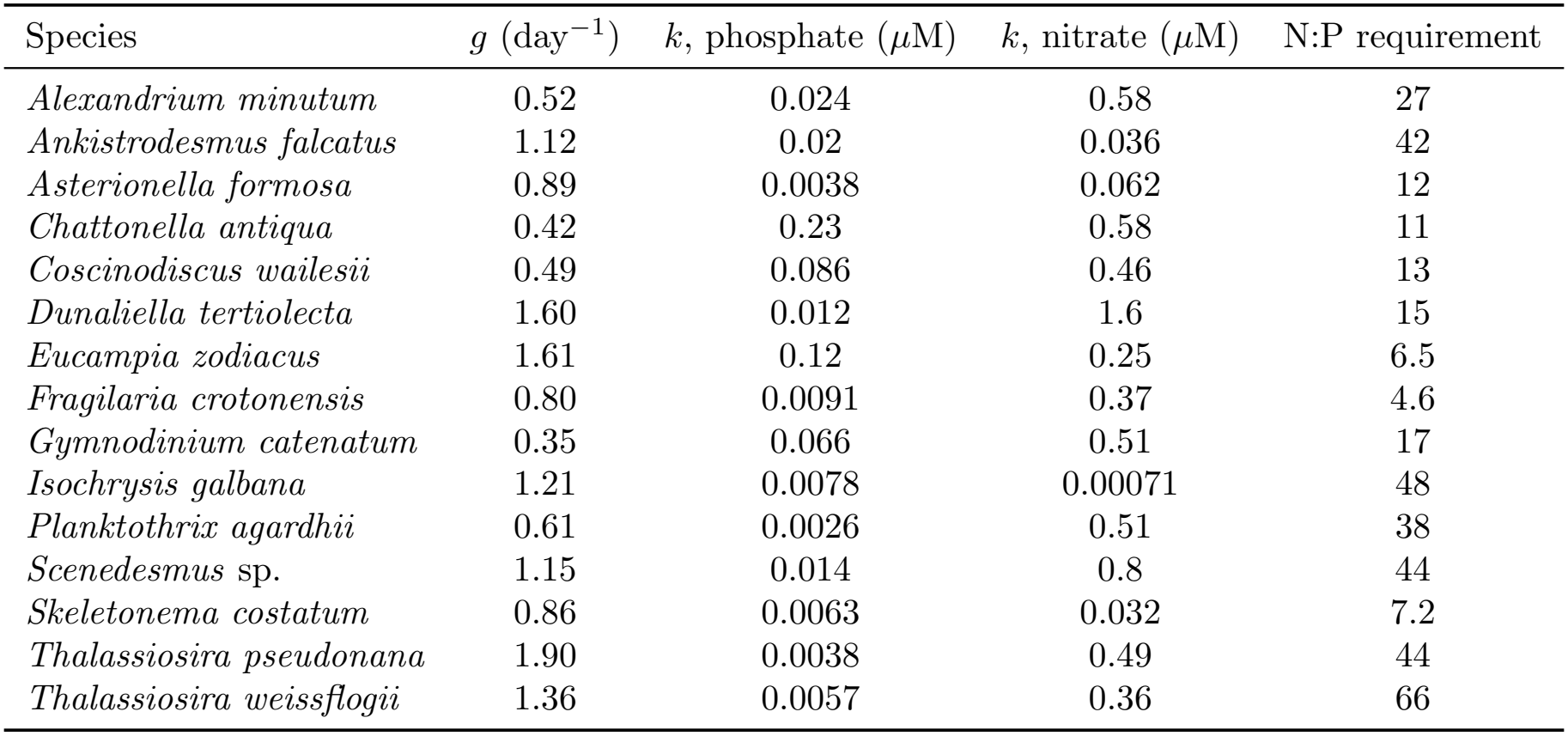
Traits of the 15 phytoplankton species of Figure 2, derived with Eq. (S15) from the data of Ref. [53].

| Species | *g* (day<sup>−1</sup>) | *k*, phosphate (μM) | *k*, nitrate (μM) | N:P requirement |
|---|---|---|---|---|
| *Alexandrium minutum* | 0.52 | 0.024 | 0.58 | 27 |
| *Ankistrodesmus falcatus* | 1.12 | 0.02 | 0.036 | 42 |
| *Asterionella formosa* | 0.89 | 0.0038 | 0.062 | 12 |
| *Chattonella antiqua* | 0.42 | 0.23 | 0.58 | 11 |
| *Coscinodiscus wailesii* | 0.49 | 0.086 | 0.46 | 13 |
| *Dunaliella tertiolecta* | 1.60 | 0.012 | 1.6 | 15 |
| *Eucampia zodiacus* | 1.61 | 0.12 | 0.25 | 6.5 |
| *Fragilaria crotonensis* | 0.80 | 0.0091 | 0.37 | 4.6 |
| *Gymnodinium catenatum* | 0.35 | 0.066 | 0.51 | 17 |
| *Isochrysis galbana* | 1.21 | 0.0078 | 0.00071 | 48 |
| *Planktothrix agardhii* | 0.61 | 0.0026 | 0.51 | 38 |
| *Scenedesmus* sp. | 1.15 | 0.014 | 0.8 | 44 |
| *Skeletonema costatum* | 0.86 | 0.0063 | 0.032 | 7.2 |
| *Thalassiosira pseudonana* | 1.90 | 0.0038 | 0.49 | 44 |
| *Thalassiosira weissflogii* | 1.36 | 0.0057 | 0.36 | 66 |

### Founder control

For every pair and 241 N:P ratios between 0.3 and 3000 we computed the growth exponents of both invasions as for the random pairs of SI S3, at an average dilution rate of 0.1 per day. A pair is counted if at some ratio both monocultures exist and neither species can invade the other. In a second set, nine species for which the half-saturation constants of growth themselves were measured for both nutrients, none of the 36 pairs has founder control in a chemostat. Founder control may thus be rarer among real species than Figure 2 suggests.

### How much the lags must differ

Let the slower species of a pair, *S*, exhaust nutrient *e*_*S*_ and the faster one, *F* , nutrient *e*_*F*_ . In a rich medium Eq. (S10) can be written as

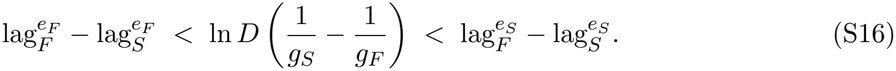

The difference between the times that the two species need to multiply *D*-fold must lie between the differences of their lags after the two kinds of starvation. No such value exists if the lags are the same in all species, or if every species has the same lag after both kinds. An example is the pair of *Skeletonema costatum* and *Thalassiosira pseudonana* at *D* = 10 in a medium with 1 *µ*M of phosphate and N:P = 18, where the former exhausts phosphate and the latter nitrate. Founder control requires that *T. pseudonana* restart more than 35 hours later than *S. costatum* after phosphate starvation. In a direct simulation it won from both starts with a lag of 32 hours, whereas with 39 hours the species that was abundant at the start won.

For Figure S6 the lags are proportional to the time starved, as in Eq. (S9) but without its upper limit. After 20 days of starvation they have a mean of 24 hours and a standard deviation of 16 hours (normal distribution, negative values set to zero), drawn independently for every species and nutrient. We compare the 105 pairs with 6,000 random pairs from the two-species pool of Figure 3. Relative to growth, random species have the same lags: one hour on average, with a standard deviation of 40 minutes, after 20 hours. Their pairs are counted in the same way, as those with founder control at some N:C ratio of the medium (121 ratios for both groups). Carbon is fixed at 100 *k*_0_, close to the richness of 1 *µ*M of phosphate, which is 83 times the median half-saturation constant of the 15 species. The growth of the invader is computed along the cycle of the resident without assuming that booms run to completion, so that the calculation extends to the chemostat.

**Figure S6:**
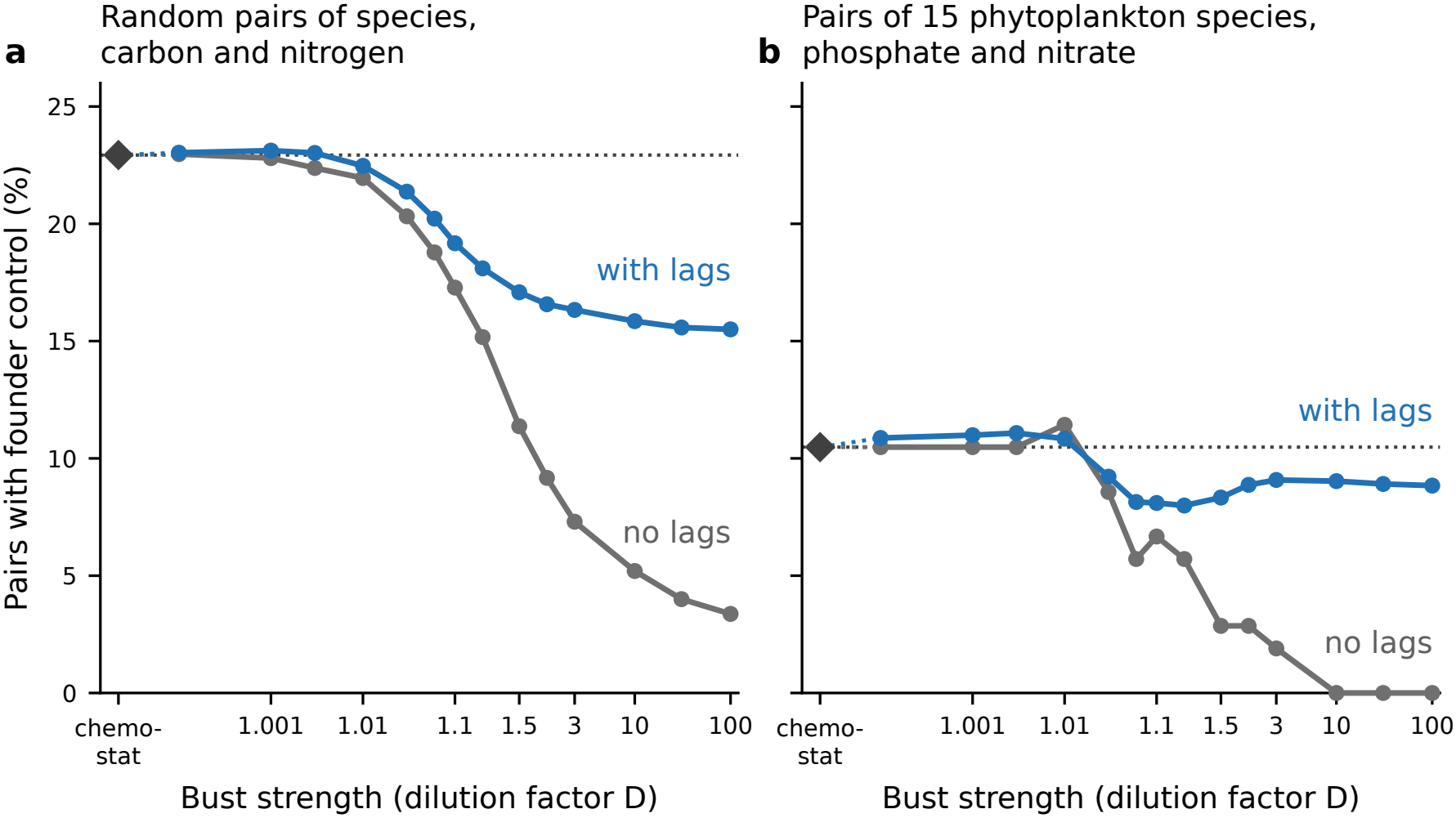
With lags that grow with the time starved, founder control stays common at strong dilution, in random pairs and in pairs of real species. Percentage of pairs with founder control at some ratio of the two nutrients against the dilution factor (logarithmic scale of *D* − 1), without lags and with lags. Diamonds and dotted lines: chemostat. (a) 6,000 random pairs of species that compete for carbon and nitrogen. (b) The 105 pairs of the 15 phytoplankton species of Table S3, which compete for phosphate (1 *µ*M) and nitrate; mean over 200 random draws of all lags.

Without lags founder control is lost with increasing *D* in both groups. Lags that grow with the time starved limit this loss: at every *D* between 1.5 and 100, 16 to 17% of the random pairs and 8 to 9% of the real pairs have founder control, against 23% and 10.5% in the chemostat. The reason is that the time starved, and with it the difference between two lags, grows about as ln *D*, and so does the difference between the growth times in Eq. (S16). Toward *D* = 1 the cells starve for ever shorter times, and the curves with and without lags approach the chemostat together. The real species start from a lower level because fewer of their pairs have a trade-off, in which each species has the lower break-even concentration for one of the two nutrients: 30% against 49% of the random pairs. In the 15 species the two break-even concentrations are positively correlated (correlation of their logarithms 0.43).

The real species regain the chemostat level if the standard deviation of the lags is about 20 hours after 20 days, or one hour for every day of starvation, at *D* = 2, 10 and 100 alike. That the two lags of a species are independent is an assumption, and it gives lags their largest effect: at *D* = 10 and a standard deviation of 16 hours the percentage of pairs falls from 9% for independent lags to 7% and 4% if the two lags are correlated with a coefficient of 0.5 and 0.8, and to 1% if they are equal. Most pairs with founder control at *D* = 10 are not among those that have it in the chemostat.

### Measured lags

The time before cell division resumes after a nutrient is supplied again has been measured for several of these species or their genera. In two of the studies compiled in Ref. [66] several species were starved for nitrogen under the same conditions. After one day the lags of seven species ranged from zero to three days, with a standard deviation of about 23 hours (midpoints of the reported ranges). After three days the lag was zero in *Dunaliella tertiolecta*, 4 hours in *S. costatum*, 9 hours in *Isochrysis galbana* and more than 24 hours in *T. pseudonana*, and the standard deviation over six species was at least 11 hours. *T. weissflogii* needed 37 hours to divide again when its growth had been stopped for one day by the lack of nitrate [67]. In a model that reproduces batch cultures of *Alexandrium minutum* growth is delayed by two to three days after a pulse of phosphate [68]. After about 27 days of nutrient limitation, close to the 23 days between transfers at *D* = 10 in our calculation, the lags of *Pseudo-nitzschia australis* and *P. pungens* differed by four to five days at 12 to 16 ^°^C, and *S. costatum* did not resume growth during the experiment [69]. These differences between species are larger than the one hour per day of starvation that restores the chemostat level.

Two assumptions of the calculation are less certain. First, the measured lags do not always grow with the time starved. They did in earlier experiments with *T. weissflogii* discussed in Ref. [67], where the lag increased with the degree of nitrogen starvation to 16 hours. In *S. costatum*, however, different studies found 24 to 72 hours after one day without nitrogen, 4 hours after three days and 48 hours after seven days [66]. Between about 12 and 27 days of nutrient limitation, at the same temperatures as above, the lag rose from one or two days to seven or eight in *P. australis*, but not consistently in *P. pungens* [69]. Second, most lags were measured after nitrogen starvation only. One study measured both kinds in *Scenedesmus quadricauda* and another in two more algae [66]: 12 and 12 hours after nitrogen and phosphorus starvation in *S. quadricauda*, 48 and 48 hours in *S. costatum*, and 48 and 24 hours in *Pavlova lutheri*. The cells had not been starved equally long, however: for 2 and 3 days, 7 and 3 days, and 15 and 3 days. In *T. weissflogii* the two lags were very different after the same time, one day without growth: 8 hours after silicon was added to silicon-starved cells their number had risen by 14%, whereas nitrogen-starved cells increased significantly only after the 37 hours given above [67].

## S8 Communities that do not settle

### How many there are

The count of SI S3 follows every inoculum for a time 1500*/δ*. At *C* = 300 *k*_0_ no inoculum has settled by then in at most 0.5% of the random media for generalists and 1.1% for specialists, for all *K* and *D* of the paper. More often a few of the *K*^2^ + 31 inocula are still changing while the others have settled: this happens in 1 to 2% of the media for generalists in the chemostat, and in 4 to 10% for generalists and 2 to 14% for specialists under serial dilution. These inocula are set aside, so the count ignores alternative states that involve communities which do not settle. To see where they lead, we followed 1,768 of them 50 times longer (*K* = 3, generalists and specialists, in the chemostat and at *D* = 1.5, 10 and 100): 95% ended in a state that other inocula of the same medium had already reached, 3% in another state, and 2% were still changing.

### Oscillations

A few communities never settle but oscillate, as is known for competition for several essential nutrients [84]. To count them we followed one community, started from equal densities, in each of up to 300,000 random media for generalists with *K* = 3 at *C* = 300 *k*_0_. A community that has not settled after 1500*/δ* is followed for another 600*/δ*. It oscillates if the density of a species that reaches 1% of the biomass goes up and down at least twice without fading. All candidates were confirmed in longer and more accurate runs. Of the communities that had neither settled nor oscillated, 7,654 were followed longer, and only 9 of them turned out to oscillate; the others only drift slowly.

**Figure S7:**
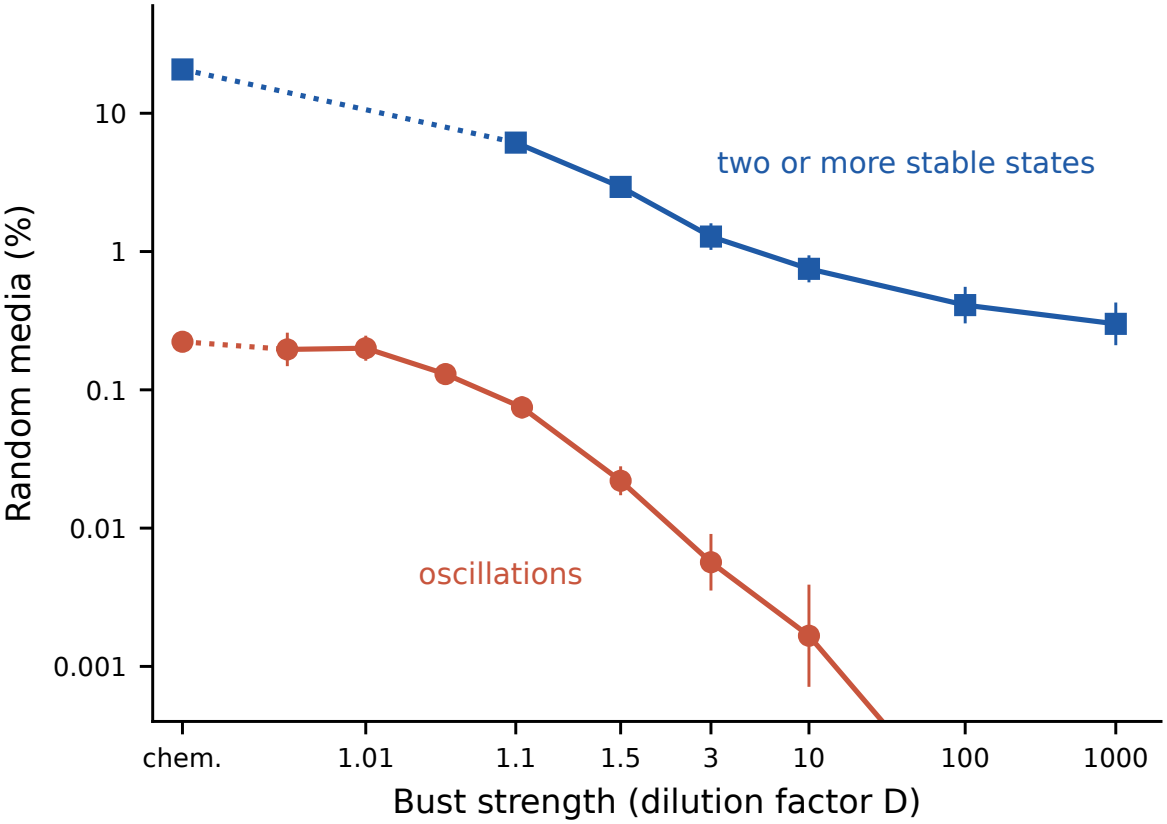
Oscillations are rare, and busts remove them. Percentage of random media in which the community oscillates (circles) and in which two or more stable states are possible (squares), against the bust strength, for the same pools of generalists with *K* = 3 at *C* = 300 *k*_0_. In these pools the half-saturation constants of a species for the sources of an element are independent, which makes oscillations about 50 times more common than in the pools of the paper. 25,000 to 300,000 media for each circle and 3,000 to 10,000 for each square (ten inocula per medium). No oscillation was found at *D* = 100 and *D* = 1000 (95% upper limit 0.0012%), where the line leaves the panel. Bars: 95% intervals.

For the pools of the paper oscillations are extremely rare: in the chemostat we found them in 14 of 300,000 random media, or 1 in about 20,000, whereas two or more stable states are possible in 1 medium out of 4. This is too rare to measure how they depend on dilution. They are more common if the half-saturation constants of a species for the *K* sources of an element are drawn independently of each other, with the same total spread of 2.0, so that the sources of an element are less alike. We used such pools to see what busts do to oscillations (Figure S7). Even there only 1 in 450 random media leads to oscillations in the chemostat. Busts remove them, and from *D* = 1.5 on faster than they remove alternative stable states: 34% of the chemostat share is left at *D* = 1.11, 10% at *D* = 1.5, 2.5% at *D* = 3 and 0.7% at *D* = 10, against 30% (at *D* = 1.1), 14%, 6% and 4% for alternative stable states, and none was found in 300,000 media at *D* = 100 and at *D* = 1000. At every dilution factor oscillations are at least 80 times rarer than alternative stable states.

## S9 Numerical methods

### Integration

Communities were integrated in logarithmic densities with an adaptive Rosenbrock scheme of second order written in C. In the first pass the relative tolerance is 3 × 10^−3^; candidates for a second state are rerun at 3 × 10^−6^. For generalists at *D* = 1.1 to 1.5 at most 150 media with two or more states were rerun at each point; 3,103 of 3,110 kept them. This accuracy is needed: at a tolerance of 3 × 10^−4^ a rare species gains too little by 0.002 to 0.006 *e*-foldings per cycle, which at *D* ≥ 10 turned some media with one state into media with two. The two-species growth exponents were obtained by quadrature along the cycle of the resident. The trajectories behind the landscapes of Figure 1b were integrated with LSODA at a relative tolerance of 10^−10^.

### Extreme boom-and-bust limit

For 200 random pools with *K* = *M* = 3 at *D* = 100 serial transfer was integrated exactly from one depletion event to the next, from all nine species inoculated at low density. After 600 cycles 186 pools agreed with the one-pass rule to a relative accuracy of 10^−8^, and all eigenvalues of the numerical Jacobian were 1*/D* to 10^−9^. In the other 14 a species that loses by a small margin was still present; they agreed once it had disappeared, after 1,000 to 9,800 cycles. In Figure 4b the full model was started from equal densities in 400 random media for generalists and for specialists with *K* = 2, in 300 for specialists with *K* = 3 and in 80 with *K* = 4. The fraction of media assigned to each community in Table S2 is the determinant of the matrix whose columns are the consumption vectors of its species and unit vectors for its leftovers, each normalized to unit sum.

## Notes

https://github.com/maslov-group/C-and-N-in-boom-and-bust-paper

### Competing Interest Statement

The authors have declared no competing interest.

